# Early and parallel onset of metabolic pathways underlies the apparently slow and sequential fuel shift during starvation

**DOI:** 10.64898/2026.12.23.776354

**Authors:** Keigo Morita, Hikaru Sugimoto, Akiyoshi Hirayama, Tomoyoshi Soga, Shinya Kuroda

## Abstract

Starvation induces a gradual shift in fuel utilization from glucose to lipids. However, when and how individual molecules across multiomics layers begin to respond to starvation have been poorly characterized, especially whether the initiations occur sequentially or in parallel. Here, we investigated the temporal organization of early molecular responses to starvation in mouse liver. We estimated the onset values of molecular responses by fitting a piecewise linear model to previously published time-series multi-omics data, covering metabolites, lipids, free fatty acids and acyl species, proteins, and phosphorylation events. Onset values of a large fraction of the molecules in every omic layer were less than 2 hours of food deprivation, implying early responses to starvation in many molecules. Onset values were similar among glycogen degradation, gluconeogenesis, amino acid degradation, and fatty acid degradation, while endpoint values were different, suggesting a parallel initiation and differential completion of the responses to starvation. In a separate experiment with 30-minute sampling intervals, a substantial fraction of hepatic metabolites exhibited significant responses to starvation during the first 2 hours of food deprivation. These findings reveal widespread early and parallel molecular responses to starvation across hepatic metabolic pathways.

## Introduction

Adaptation to starvation is essential for survival. During starvation, mammals progressively shift their reliance on metabolic fuels from carbohydrates to lipids^1,2^. In the early stages of starvation, hepatic glycogenolysis contributes substantially to the maintenance of blood glucose levels. As hepatic glycogen stores decline, gluconeogenesis from substrates such as glycerol and amino acids accounts for an increasing fraction of endogenous glucose production. Meanwhile, fatty acid oxidation and ketogenesis become increasingly important for energy supply^3,4^. These metabolic processes overlap in time, and their relative contributions change over the course of starvation^1,3^. Although the progression of these metabolic changes has been extensively studied, the initiation of metabolic adaptation remains less well understood.

Several physiological responses to food deprivation occur in early phase of starvation. In mice, circulating insulin levels decrease within 2 hours of food deprivation^5^. Moreover, hypothalamic agouti-related peptide (AgRP) neurons, which promote feeding behavior, exhibit an early increase in activity following food deprivation, reaching peak activity within 30 to 60 minutes when food is removed at the onset of the dark phase^6^. These observations suggest that mammals can respond to starvation before a substantial energy deficit accumulates. An important question is how early the molecular processes underlying hepatic metabolism respond to food deprivation.

Previous transcriptomic studies have identified parallel changes in the expression of genes involved in carbohydrate, amino acid, and lipid metabolism in the liver and other metabolic organs during starvation^7,8^. However, the earliest timepoint after food deprivation in these studies were obtained after 12 hours of starvation, limiting the characterization of earlier responses. Hepatic gene expression and circulating metabolites at shorter sampling intervals has been reported with parallel changes in multiple metabolic pathways within 3 to 6 hours of food deprivation^9^. These findings suggest that molecular responses associated with different metabolic pathways may begin in parallel. The timing of these responses during the first few hours of starvation remains poorly characterized, particularly across multiomics layers of metabolic regulation.

In our previous study, we comprehensively measured the temporal responses of metabolites, lipids, free fatty acids and acyl species, proteins, and phosphorylation events in mouse liver over 24 hours of starvation^10^. We characterized the timing of these molecular responses using *t*-half values, defined as the time from food deprivation to half of the maximum absolute change from baseline. *T*-half values differed significantly among molecules associated with different metabolic pathways, including glycogen degradation, gluconeogenesis, amino acid degradation, and fatty acid degradation.

However, the timing of the initial molecular responses across these pathways remains poorly understood. A molecular response with a relatively long *t*-half values may begin early and progress slowly. Consequently, molecules associated with metabolic pathways that exhibit sequential *t*-half values may begin to respond in parallel. Characterizing the onset of individual molecular responses would therefore provide insight into how early and how broadly hepatic metabolism responds to food deprivation, as well as how the timing of these early responses varies across and within metabolic pathways.

In this study, we investigated the temporal organization of early molecular responses to starvation in mouse liver at two temporal scales. First, we reanalyzed our previously published multi-omics dataset, which comprises measurements of metabolites, lipids, free fatty acids and acyl species, proteins, and phosphorylation events at eight time points over 24 hours of food deprivation^10^. Using a piecewise linear model, we estimated the onset values of individual molecular responses and compared their distributions across and within metabolic pathways. Second, because the first timepoint after food deprivation in the original dataset was obtained at 2 hours, we performed an additional experiment in which hepatic metabolites and glycogen were measured at 30-minute intervals during the first 2 hours of food deprivation, together with time-matched fed controls. These complementary analyses allowed us to characterize the timing and extent of early hepatic molecular responses to starvation.

## Results

### Early molecular changes that could not be captured by *t*-half values

During starvation, the relative contributions of different metabolic processes to fuel supply change over time (Fig. 1A)^1,3,4^. To determine the early molecular responses associated with these processes, we examined the time courses of the molecules that respond to starvation in mouse liver, using the dataset of our previous study^10^. In this study, metabolites, lipids, free fatty acids (FFAs) and acyl species, proteins, and phosphorylation events were comprehensively measured at eight time points (0, 2, 4, 6, 8, 12, 16, and 24 hours) after food deprivation (Fig. 1B). We focused on the responsive molecules defined in that study^10^ (*P* < 0.025, one-way ANOVA). For simplicity, we refer to all of these measured species, including phosphorylation events, as molecules throughout this manuscript.

**Figure 1.**
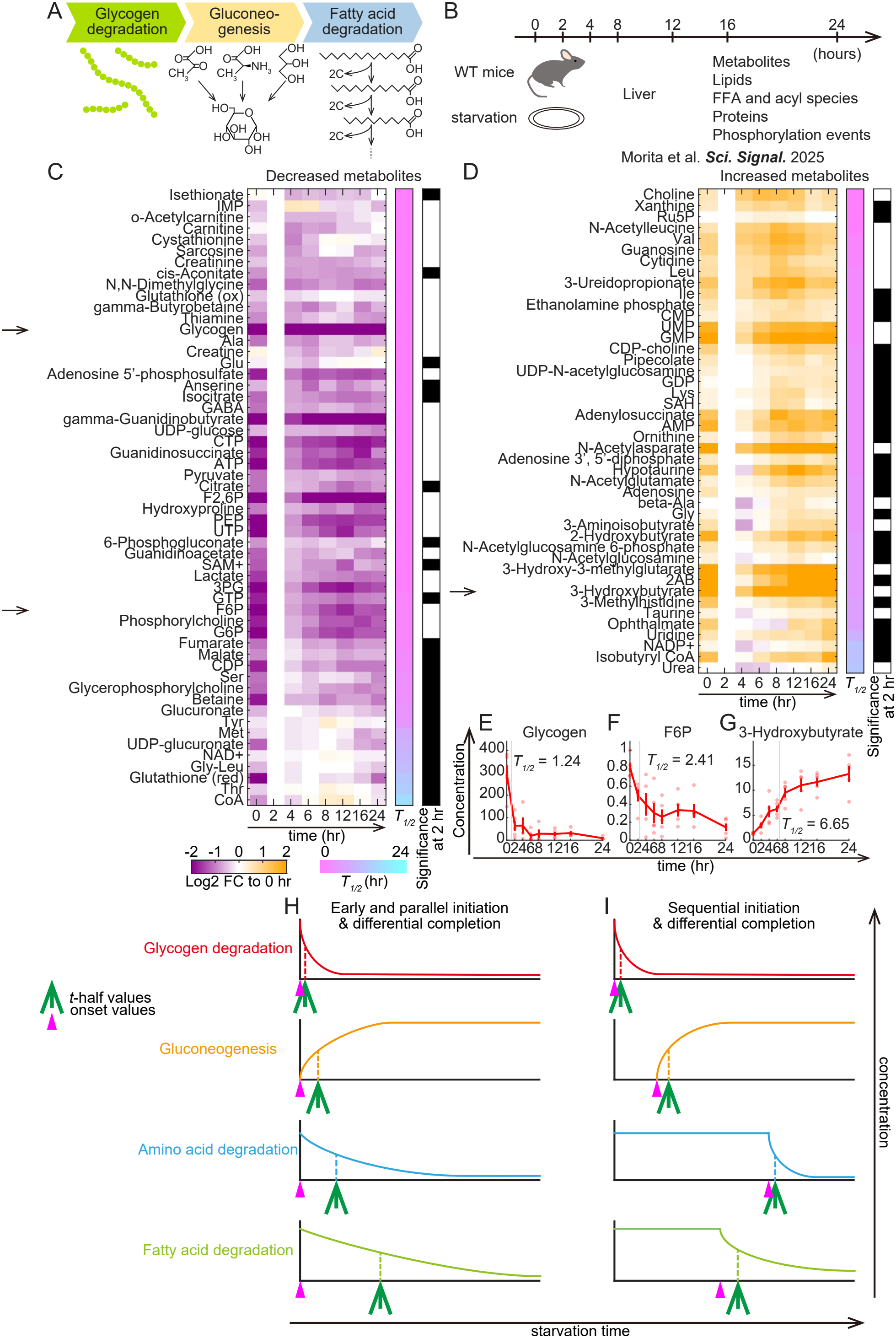
Early molecular changes that could not be captured by *t*-half values. (**A**) Schematic illustration of changes in the relative contributions of glycogenolysis, gluconeogenesis, and lipid metabolism to fuel supply during starvation. (**B**) Experimental design of the previously published time-series multi-omics dataset^10^. Mice were starved for 0, 2, 4, 6, 8, 12, 16, and 24 hours, and liver samples were collected, followed by multi-omics measurements of metabolites, lipids, FFA and acyl species, proteins and phosphorylation events. (**C** and **D**) Heatmaps of the time courses of metabolites that significantly decreased (**C**) or increased (**D**) during starvation in WT mice. The x-axis represents time, and the y-axis represents molecules sorted by their *t*-half values. Colors indicate the log2 fold change relative to 0 hours (purple, decrease; orange, increase). The *t*-half value of each metabolite is shown as a color gradient from pink (small) to cyan (large). The significance of the change between 0 and 2 hours is shown as a binary heatmap (white, significant; black, not significant). (**E**-**G**) Time courses of the concentrations of glycogen (**E**), F6P (**F**), and 3-Hydroxybutyrate (**G**). The x-axis represents time after the start of starvation, and the y-axis represents concentration. The *t*-half value (*T_1/2_*) of each is shown in the panel and indicated by a gray vertical line. (**H** and **I**) Two hypothetical patterns of molecular response timing that can give rise to differences in *t*-half values. Molecular responses may begin in parallel and progress on different timescales (**H**), or they may begin sequentially (**I**). The x-axis represents starvation time and y-axis represents the concentration of molecules.

To describe the temporal dynamics of the responses, we first calculated the *t*-half value, which was also used previously^10^. The *t*-half value is the time when the response reaches half of its maximum amplitude, and thus depends both on when the response begins and on how rapidly it proceeds. We visualized the time courses of the responsive molecules, sorted by their *t*-half values, for metabolites (decreased, Fig. 1C; increased, Fig. 1D), lipids (fig. S1A and B), FFAs and acyl species (fig. S1C and D), proteins (fig. S1E and F), and phosphorylation events (fig. S1G and H).

We next examined which molecules exhibited detectable changes during the first 2 hours of food deprivation, corresponding to the earliest sampling interval in the dataset. Significant changes between 0 and 2 hours of food deprivation (Welch’s *t*-test with Benjamini–Hochberg correction, *Q*-value < 0.1) were often observed even in molecules with small *t*-half values (Fig. 1C and D, figs. S1A-H). However, some molecules such as 3-hydroxybutyrate and urea showed significant changes between 0 and 2 hours of food deprivation despite the large *t*-half values. In addition, glycogen (Fig. 1E), F6P (Fig. 1F), and 3-hydroxybutyrate (Fig. 1G)—representing glycogen degradation, gluconeogenesis, and fatty acid degradation, respectively—all began to respond within 2 hours of food deprivation despite their differing *t*-half values (Fig. 1C and D, arrows).

These observations raised the possibility that early molecular responses extend across metabolic processes with different *t*-half values. Differences in *t*-half values can arise when molecular responses begin in parallel and progress on different timescales (Fig. 1H), when they begin sequentially (Fig. 1I), or through a combination of these temporal patterns. Although comparisons with baseline indicated whether a change was detectable at a given sampling time, they did not establish when the change began. We therefore estimated the onset time of each molecular response using its entire time course.

### Early molecular responses across multiple omic layers

Molecular responses with the same *t*-half values can differ in their onset and subsequent progression. For example, an early response that progresses slowly and a later response that progresses rapidly can reach half of their respective amplitudes at the same time (Fig. 2A). To distinguish these temporal characteristics, we fitted a piecewise linear model to the measured time course of each molecule (Fig. 2B). The model comprises an initial plateau, a linear transition, and a final plateau. We defined the onset and endpoint as the beginning and end of the linear transition, respectively. The fitted parameters were the onset time, the slope of the transition, and the initial level. The endpoint was calculated from the estimated onset and the *t*-half values assuming that the *t*-half values occurred at the midpoint of the transition (Materials and methods).

**Figure 2.**
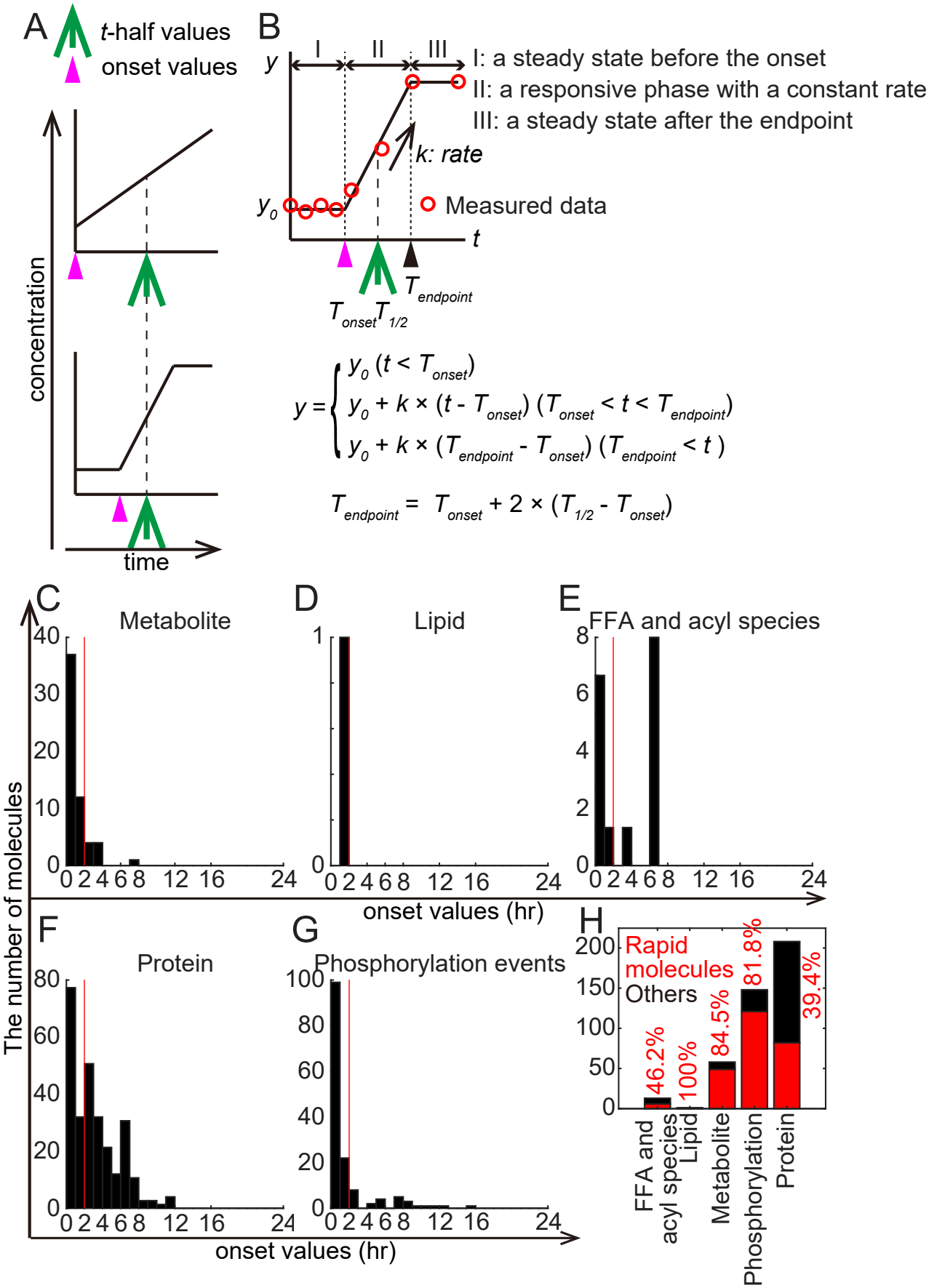
Estimated onset values of molecular responses across omic layers. (**A**) Schematic illustration of the relationship between onset time and *t*-half values. The x-axis represents starvation time, and the y-axis represents concentration. Black solid lines indicate responses to starvation. The green arrow indicates the *t*-half value, and the magenta arrowhead indicates the onset value, defined as the time at which the response initiates. A response that initiates early but progresses slowly (top) and a response that initiates late but progresses rapidly (bottom) cannot be distinguished by *t*-half values. (**B**) Piecewise linear model used to estimate molecular response timing. The model comprises an initial plateau (I), a linear transition (II), and a final plateau (III). The x-axis represents time, and the y-axis represents the concentration of the molecule. Red circles represent measured data; the magenta arrowhead indicates the inferred onset value; green arrow indicates the *t*-half value; the black arrowhead indicates the endpoint value. The black solid line represents the reconstructed time course of the molecular concentration using the estimated parameters (the onset value, the rate, and initial concentration). (**C-G**). Distributions of the estimated onset values of responsive metabolites (**C**), lipids (**D**), FFA and acyl species (**E**), proteins (**F**), and phosphorylation events (**G**). The x-axis represents onset values (hours) and the y-axis represents the number of molecules. The red solid line indicates 2 hours after the start of starvation. Responsive molecules were defined in the previous study^10^. (**H**) The numbers and proportions of early molecules, whose onset values were less than 2 hours, in each omics layer. The x-axis represents the omics layer, and the y-axis represents the number of molecules. Red bars indicate the rapid molecules, while black bars indicate other molecules. The proportions of rapid molecules are noted in red.

We fitted this model to the measured time courses in our previous study^10^ (Fig. 1B) and inferred the onset values of responsive metabolites (Fig. 2C, fig. S2A-C), lipids (Fig. 2D, fig. S2D-F), FFAs and acyl species (Fig. 2E, fig. S2G-I), proteins (Fig. 2F, fig. S2J-L), and phosphorylation events (Fig. 2G, fig. S2M-O) (Table S1). To assess the goodness of fit, we calculated the R-squared values between measured and simulated time-courses using the estimated parameters. Many responsive molecules exhibited R-squared values greater than 0.6 (fig. S2A, D, G, J, and M), indicating a high degree of agreement between the reconstructed and measured time courses. To assess the robustness of the parameter estimation, we repeated the estimation using five reduced datasets, each generated by omitting one observation at each sampling time (Materials and methods). Many responsive molecules exhibited standard deviations of less than 2 hours (fig. S2B, E, H, K, and N), indicating a high reproducibility of the inference. For subsequent analyses, we selected molecules with R-squared values greater than 0.6 and standard deviations of the onset values less than 2 hours (fig. S2C, F, I, L, and O).

To further confirm that the estimated onset values are robust to the formulation of our model, we re-estimated the onset values across all omics layers using a Bayesian change-point approach (mcp)^11^ with equivalent prior information. The Bayesian model shared the three-phase structure of the primary model but allowed the second change point to be estimated as a free parameter. (Materials and methods), and obtained consistent results (fig. S3, Table S2).

Molecules with estimated onset times of less than 2 hours were present in all five omic layers (Fig. 2C–G). Among the molecules retained for analysis, more than half of the metabolites, lipids, and phosphorylation events had estimated onset times within this interval. Approximately 30–50% of the FFAs and acyl species and proteins also exhibited early estimated onset times (Fig. 2H). Thus, early responses to starvation extended across multiple molecular layers, encompassing changes in metabolite and lipid levels, protein abundance, and phosphorylation.

### Parallel onset values across metabolic pathways

We next examined whether early molecular responses were sequential or parallel across multiple metabolic pathways involved in adaptation to starvation. We classified molecules into the following metabolic pathways using Kyoto Encyclopedia of Genes and Genomes (KEGG) database^12–14^: glycogen degradation (“starch and sucrose metabolism” in KEGG), gluconeogenesis (“glycolysis/gluconeogenesis” in KEGG), amino acid degradation via urea cycle (“arginine biosynthesis” in KEGG), and fatty acid degradation (“fatty acid degradation” in KEGG). For fatty acid degradation, we manually curated some FFA and acyl species because “fatty acid degradation” in KEGG does not include all the measured FFA and acyl species. These metabolic pathways represent the major metabolic fuels utilized during starvation^1,2^.

We compared onset values (Fig. 3A), endpoint values (Fig. 3B), and *t*-half values (Fig. 3C) across these metabolic pathways. Onset values were not significantly different among metabolic pathways (Fig. 3A), whereas endpoint values (Fig. 3B) and *t*-half values (Fig. 3C) differed significantly, with gluconeogenesis being the earliest and fatty acid degradation the latest. These data suggest that responses to starvation are initiated early and in parallel and completed at different times (Fig. 1H), rather than through sequential activation of metabolic pathways (Fig. 1I).

**Figure 3.**
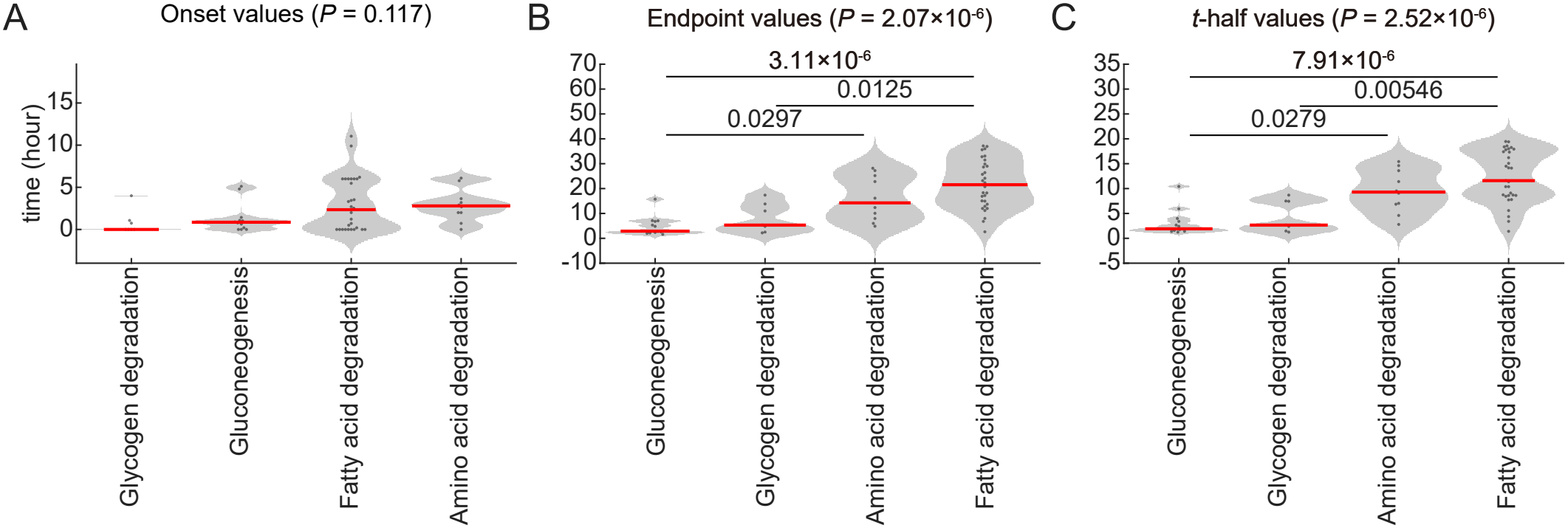
Distributions of onset values among metabolic pathways. Distributions of onset values (**A**), endpoint values (**B**), and *t*-half values (**C**) of responsive molecules (metabolites, lipids, FFA and acyl species, proteins, and phosphorylation events) in the indicated metabolic pathways. The metabolic pathways are ordered along the x-axis by the median onset (**A**), endpoint (**B**), and *t*-half (**C**) values (red line) with each molecule represented by a dot. The y-axis represents the onset (**A**), endpoint (**B**), and *t*-half (**C**) values. *P* values by Kruskal-Wallis test are shown above the panels and those by Dunn-Šidák test are shown above the lines indicating the pairs of metabolic pathways with significant differences (*P* < 0.05).

### Distribution of onset values within each metabolic pathway

Although the onset values were similar among metabolic pathways, their distributions within each metabolic pathway varied (Fig. 3A). The onset values of glycogen degradation and gluconeogenesis showed narrow distributions, whereas a wide variance was observed in amino acid degradation. Fatty acid degradation exhibited a bimodal distribution of onset values.

To precisely characterize the distribution of onset values within each metabolic pathway, we visualized the onset values on a metabolic map based on KEGG database^12–14^. In the metabolic maps in this section (Figs. 4, 5, 6, and 7), circles and diamonds connected by lines represent metabolites/lipids/FFA and acyl species and the reactions between them. Squares represent metabolic enzymes, either their abundance or phosphorylation. Phosphorylation events are indicated by the prefix "p" with the phosphorylation site (e.g., pGys2 (S684)). The frame of each symbol indicates responsiveness: solid and dotted lines denote significant and non-significant responses to starvation, respectively. Colors represent onset values on a continuous scale from magenta (early) to cyan (late).

**Figure 4.**
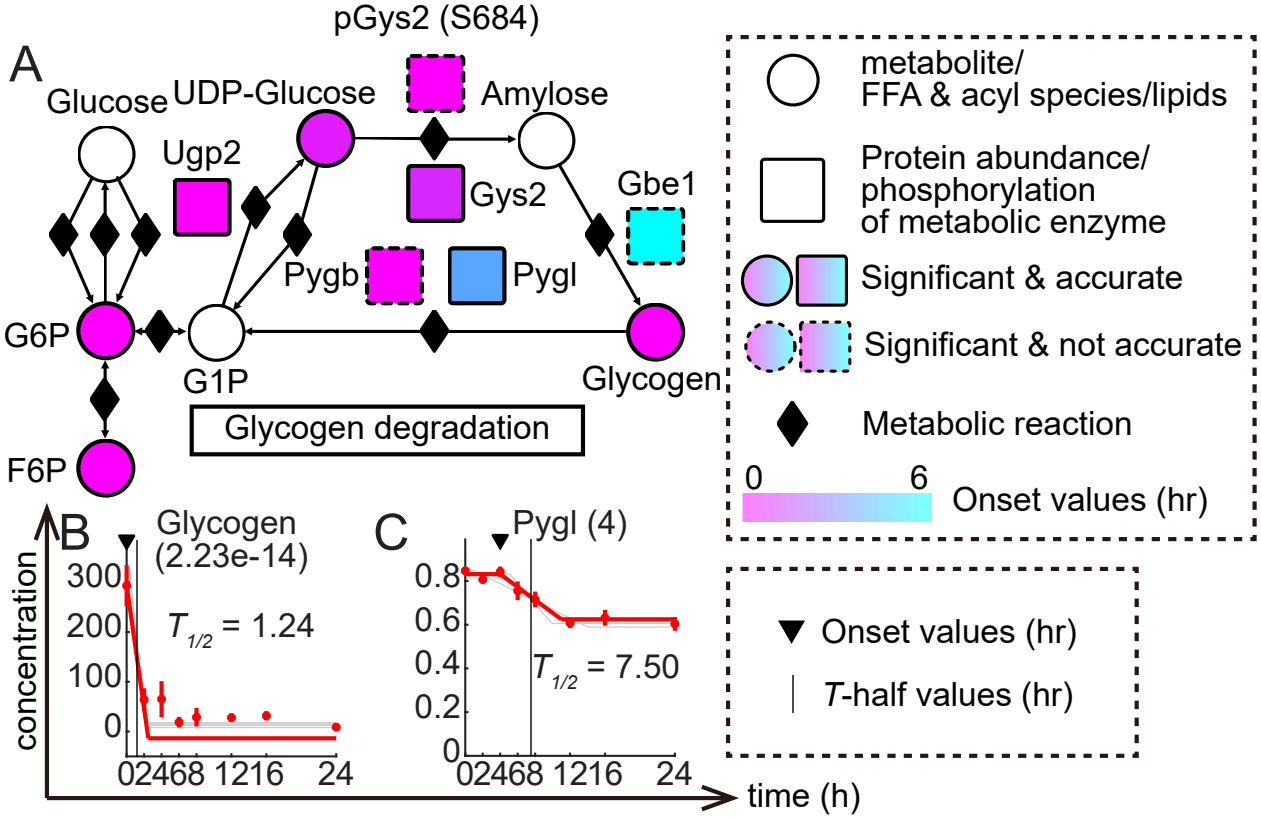
Onset values within the glycogen degradation pathway. (**A**) Onset values within the glycogen degradation pathway. Circles represent metabolites, FFA and acyl species, and lipids. Diamonds represent metabolic reactions and are connected to circles by lines. Squares represent metabolic enzymes, indicating either their protein abundance or phosphorylation. Phosphorylation is denoted by the prefix "p," with the phosphorylation site given in parentheses (e.g., pGys2 (S684)). Solid frames indicate that the inferred onset value passed our quality check, whereas dashed frames indicate that it did not. Colors represent onset values on a continuous scale from magenta (early) to cyan (late). (**B** and **C**) Time courses of concentration of glycogen (**B**) and Pygl (**C**). The x-axis represents time after the start of starvation, and the y-axis represents concentration. Measured data are shown by red dots (mean) and error bars (SEM). *T*-half values are shown in each panel (*T_1/2_*) and indicated by black vertical lines. Red lines indicate simulated time courses using the estimated parameters. Gray lines indicate simulated time courses using the estimated parameters in each reduced dataset (Materials and methods). Onset values are shown in parentheses following the name of the molecule and indicated by arrowheads.

**Figure 5.**
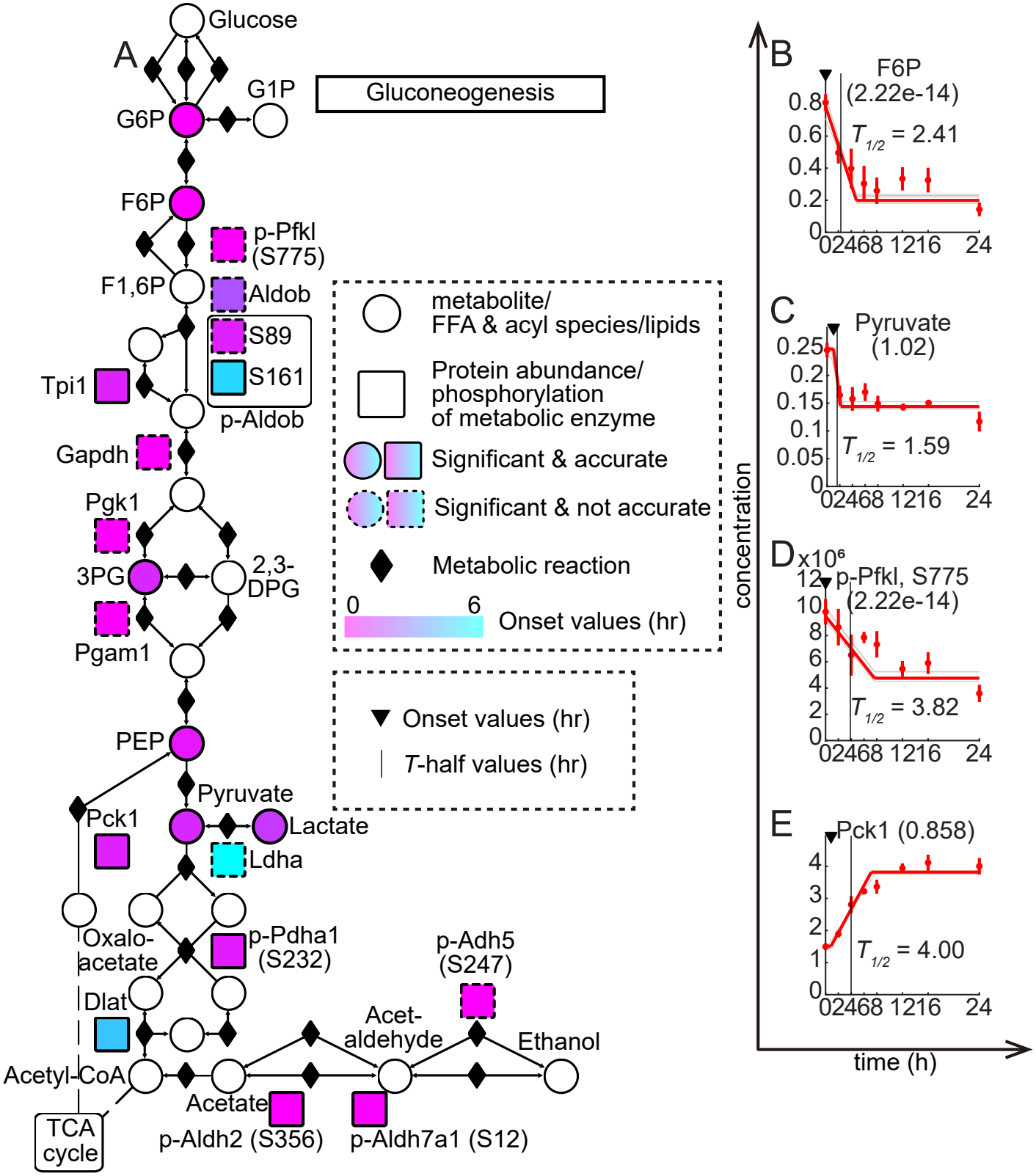
Onset values within the gluconeogenesis pathway. (**A**) Onset values within the gluconeogenesis pathway. Circles, squares, diamonds, frames, and colors are as defined in Fig. 4. (**B-E**) Time courses of concentration of F6P (**B**), pyruvate (**C**), p-Pfkl (**D**), and Pck1 (**E**). Time courses are shown as in Fig. 4.

**Figure 6.**
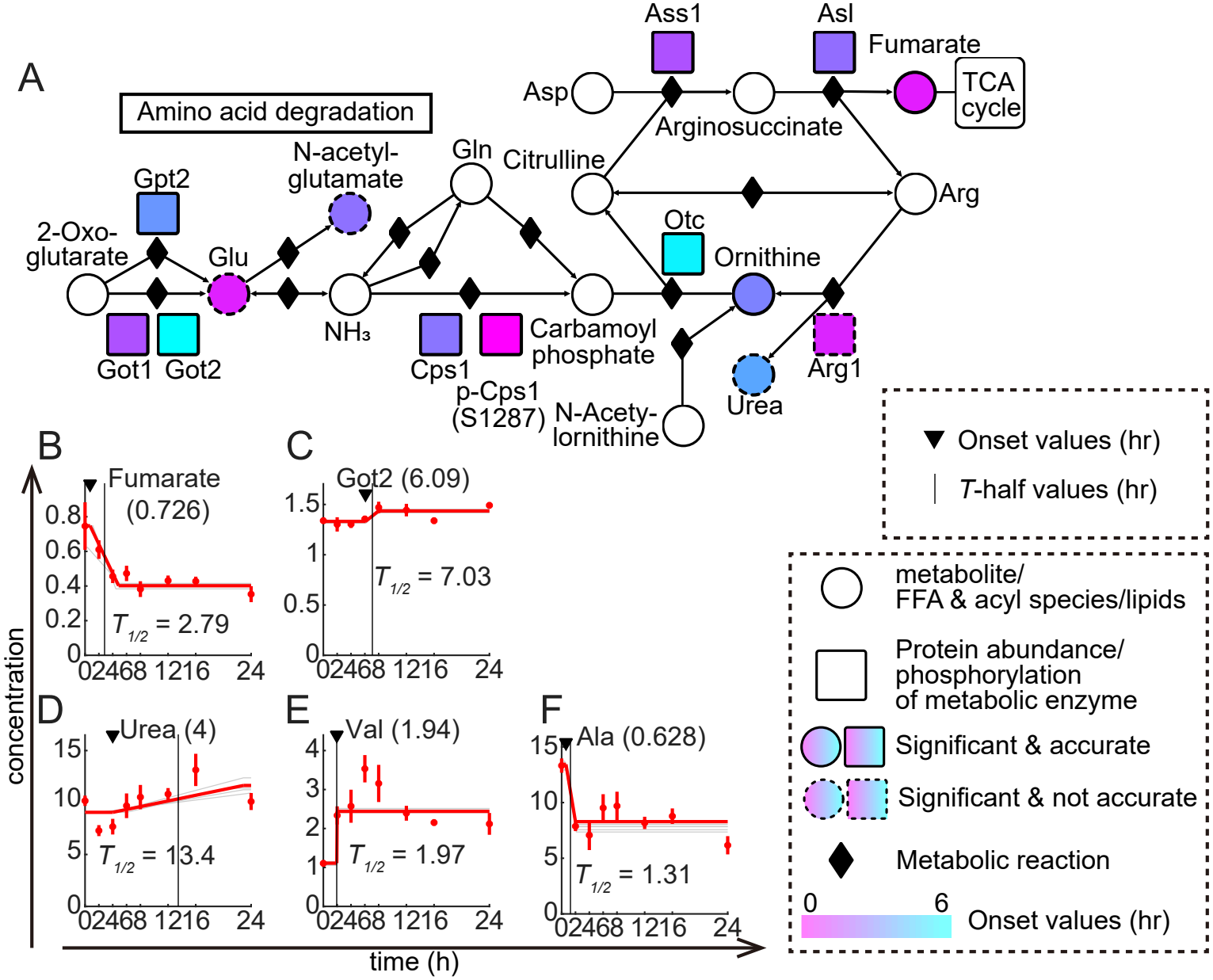
Onset values within the amino acid degradation pathway. (**A**) Onset values within the amino acid degradation pathway. Circles, squares, diamonds, frames, and colors are as defined in Fig. 4. (**B-F**) Time courses of concentration of fumarate (**B**), Got2 (**C**), urea (**D**), valine (**E**), and alanine (**F**). Time courses are shown as in Fig. 4.

Within glycogen degradation (Fig. 4A), glycogen showed onset of decrease within 2 hours (2.23e-14 hours, Fig. 4B) and was rapidly depleted. However, Pygl, a metabolic enzyme responsible for glycogen degradation, did not increase but rather showed a later onset of decrease (4 hours, Fig. 4C) than glycogen, beginning only after glycogen was completely consumed (Fig. 4B).

Within gluconeogenesis (Fig. 5A), key metabolites such as F6P (Fig. 5B) and pyruvate (Fig. 5C), as well as p-Pfkl (S775) (Fig. 5D), a glycolysis-activating phosphorylation^15^, and Pck1 (Fig. 5E), a key gluconeogenic enzyme^16^, all showed early onset of responses to starvation within 2 hours.

Within amino acid degradation, onset values varied widely among metabolites and metabolic enzymes (Fig. 6A); for example, fumarate showed an early onset (0.726 hours, Fig. 6B), whereas Got2 showed a late onset (6.09 hours, Fig. 6C). Notably, urea, a final product of amino acid degradation, initially decreased before increasing in concentration (Fig. 6D). These complex dynamics may reflect the diverse responses of individual amino acids. For example, valine increased (Fig. 6E), whereas alanine decreased (Fig. 6F). Note that urea and valine did not pass our QC.

Fatty acid degradation is a process in mitochondria to degrade fatty acids to produce ketone body such as 3-Hydroxybutyrate (Fig. 7A). Within fatty acid degradation (Fig. 7B), some molecules showed onset values within 2 hours (Fig. 7C-M), others showed onset values approximately 10 hours (Figs. 7N, and O), consistent with the bimodal distribution of onset values (Fig. 3A). Cpt1a, a rate-limiting enzyme of fatty acid degradation, showed early onset of increase (Fig. 7C). Significantly changed FFAs (18:1; Fig. 7D, 20:5; Fig. 7E, and 22:6; Fig. 7F) and long-chain acyl-carnitines (18:0; Fig. 7G) also showed early onset of increase within 2 hours of starvation. Phosphorylation of several metabolic enzymes, including p-Acox1 (Fig. 7H), and p-Ehhadh at four phosphorylation sites (Fig. 7I-L), exhibited early onset of responses to starvation. Notably, 3-Hydroxybutyrate, a ketone body produced as a final product of fatty acid degradation, also showed early onset of increase (Fig. 7M). By contrast, protein abundance of some metabolic enzymes initiated their responses to starvation at around hours, including Acox1 (Fig. 7N) and Ehhadh (Fig. 7O).

**Figure 7.**
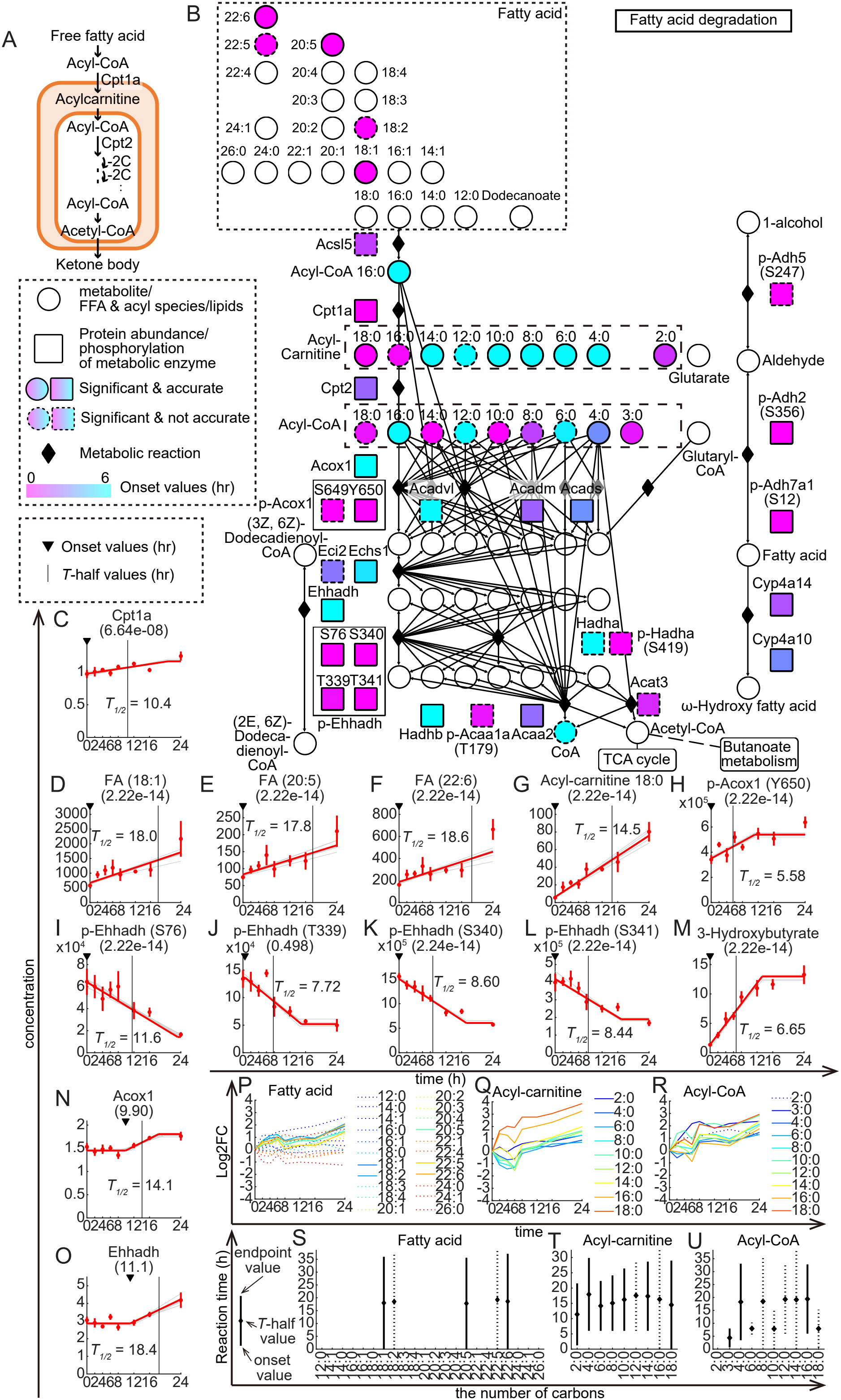
Onset values within the fatty acid degradation pathway. (**A**) Schematic representation of the fatty acid degradation pathway. (**B**) Onset values within the fatty acid degradation pathway. Circles, squares, diamonds, frames, and colors are as defined in Fig. 4. (**C-O**) Time courses of Cpt1a (**C**), FA (18:1) (**D**), FA (20:5) (**E**), FA (22:6) (**F**), acyl-carnitine 18:0 (**G**), p-Acox1 (**H**), p-Ehhadh (S76) (**I**), p-Ehhadh (S339) (**J**), p-Ehhadh (S340) (**K**), p-Ehhadh (S341) (**L**), 3-hydroxybutyrate (**M**), Acox1 (**N**), and Ehhadh (**O**). Time courses are shown as in Fig. 4. (**P-R**) Log2-transformed time courses of free fatty acids (**P**), acyl-carnitines (**Q**), and acyl-CoAs (**R**). The x-axis represents time, and the y-axis represents the log2-transformed ratio of concentration at each time point relative to the pre-starvation level (0h). Colors represent acyl-chain length. (**S-U**) Relationships between acyl-chain length and reaction time of significantly changed free fatty acids (**S**), acyl-carnitines (**T**), and acyl-CoAs (**U**). The x-axis represents acyl-chain length, and the y-axis represents reaction time. Solid and dotted lines indicate molecular responses that met and did not meet the quality control criteria for onset estimation, respectively. The lower edge of each line indicates the onset value, and the upper edge indicates the endpoint value. Squares represent *t*-half values.

### Structured onset values along the position of fatty acid degradation pathway

To examine how the onset is organized within the fatty acid degradation pathway, we visualized the log2-transformed time-courses of FFAs (Fig. 7P), acyl-carnitines (Fig. 7Q), and acyl-CoAs (Fig. 7R). We then plotted their onset, endpoint, and *t*-half values against acyl-chain lengths for FFAs (Fig. 7S), acyl-carnitines (Fig. 7T), and acyl-CoAs (Fig. 7U). These plots revealed that the abundances of molecules corresponding to the entry and exit of the pathway showed onset values within 2 hours. At the entry, significantly changed FFAs (18:1, 20:5, and 22:6) showed onset values within 2 hours (Fig. 7S), as did long-chain acylcarnitines (18:0), which are transported into mitochondria (Fig. 7T). At the exit, short-chain acylcarnitine (2:0) and acyl-CoA (3:0), corresponding to the end products of β-oxidation, also showed onset values within 2 hours (Fig. 7T and U). In contrast, medium-chain acylcarnitines (4:0, 6:0, 8:0, 10:0, 12:0, and 14:0), which represent the intermediate steps of β-oxidation, showed onset values more than 5 hours (Fig. 7T). Enzyme abundance for the intermediate steps of β-oxidation showed onset values approximately 10 hours (Fig. 7N and O), while phosphorylation of them showed onset values within 2 hours (Fig. 7H-L).

Taken together, molecules at the entry and exit of the fatty acid degradation pathway showed onset values within 2 hours, whereas those at the intermediate steps showed later onset than the molecules at the entry and exit of the fatty acid degradation pathway. These results indicate that the onset of fatty acid degradation is structured by the position along the pathway rather than being uniformly early.

### Widespread early and parallel changes in the hepatic metabolome during the first two hours of food deprivation

Our analysis of the 24-hour multi-omics dataset suggested that a substantial fraction of molecular responses began within the first 2 hours of food deprivation. However, because the original dataset contained no intermediate measurements between 0 and 2 hours, the temporal profiles of these early responses remained unresolved. To characterize hepatic metabolic changes during this interval, we performed an additional experiment with a sampling interval of 30 minutes (Fig. 8A). Liver samples were collected at 0, 30, 60, 90, and 120 minutes after food deprivation. Time-matched fed mice subjected to the same handling procedures were included as controls.

**Figure 8.**
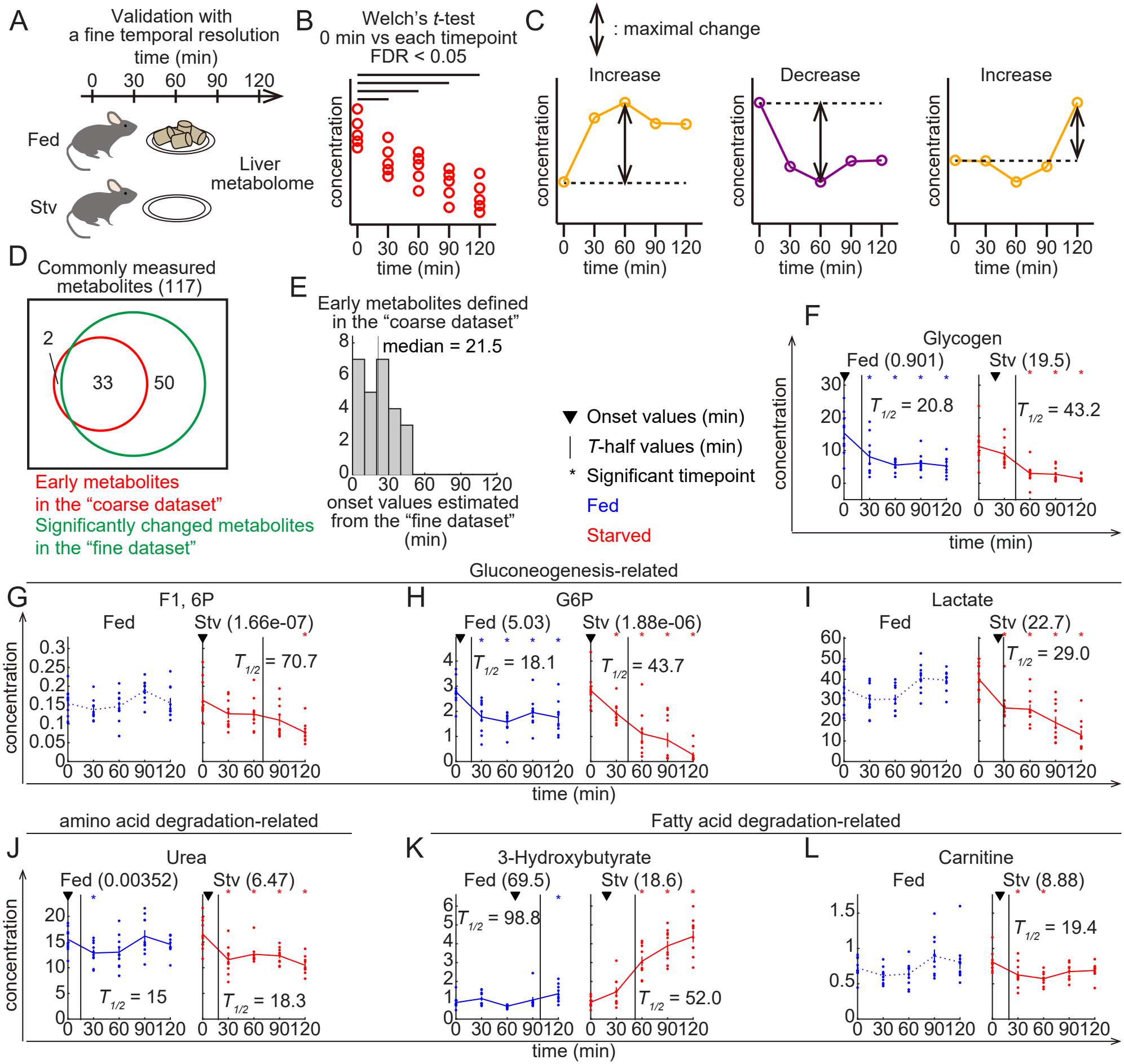
Hepatic metabolite dynamics during the first two hours of food deprivation. (**A**) Design of the validation experiment. Mice were fed or starved for 0, 30, 60, 90, and 120 minutes, and liver samples were collected for metabolomic measurements. (**B**) Welch’s *t*-test comparing the concentration at 0 minutes with each subsequent time point. *Q*-value threshold was set at 0.05. (**C**) Definition of increased or decreased metabolites. If the concentration at the most changed significant time point was higher than at 0 minutes, the metabolite was defined as increased. If the concentration at the most changed significant time point was lower than that at 0 minutes, the metabolite was defined as decreased. (**D**) Venn diagram showing the overlap between early metabolites defined in the “coarse dataset” (red) and significantly changed metabolites in the “fine dataset” (green) among all commonly measured metabolites. (**E**) Distribution of onset values estimated from the “fine dataset” for metabolites defined as rapid in the “coarse dataset”. (**F-L**) Time courses of glycogen (**F**), F1,6P (**G**), G6P (**H**), lactate (**I**), urea (**J**), 3-hydroxybutyrate (**K**), and carnitine (**L**) in fed (blue) and starved (red) conditions. The x-axis represents time after the start of starvation, and the y-axis represents concentration. Dots represents data. Solid (for molecules with significant changes) and dotted (for molecules without significant changes) lines represent mean. Bars represent SEM. *T*-half values are shown in each panel (*T_1/2_*) and indicated by dotted vertical lines. Onset values are shown in parentheses following the name of the molecule and indicated by arrowheads.

We selected the metabolome for this experiment based on the response timing and measurement variability observed in the original multi-omics dataset. Metabolites and phosphorylation events exhibited earlier estimated onset values than proteins (fig. S4). Among these two omics layers, the estimated number of biological replicates required to detect early changes was substantially smaller for metabolites than for phosphorylation events (Table S3). We therefore measured hepatic metabolites together with glycogen content in both fed and starved mice (Table S4).

We first examined temporal changes in metabolite levels separately in fed and starved mice. To detect significant differences, we performed Welch’s *t*-tests comparing the concentration of each metabolite at 0 minutes with that at each subsequent time point under each condition (fed or starved), using a *Q*-value threshold of 0.05 (Fig. 8B). We defined increased or decreased metabolites as those whose concentration at the most significantly changed time point was higher or lower, respectively, than at 0 minutes under each condition (Fig. 8C). In total, 87 among 122 measured metabolites were increased or decreased metabolites in starved condition, suggesting that most metabolites were significantly responsive to starvation within 2 hours after food deprivation. Note that 57 metabolites even in fed condition were significantly changed within 2 hours.

To characterize the overall patterns of early metabolic changes, we performed hierarchical clustering of metabolites that exhibited significant temporal changes in either condition (fig. S5). Based on silhouette coefficients (fig. S5A), we clustered metabolites, including glycogen content, into three clusters (fig. S5B). We visualized the temporal changes of all metabolites using a heatmap with a dendrogram (fig. S5C), accompanied by color bars showing the classification of increased or decreased metabolites (fig. S5D), and heatmaps showing *t*-half (fig. S5E), onset (fig. S5F), endpoint (fig. S5G) values, and initial significant timepoints (fig. S5H). Cluster 1 comprises metabolites that increased in both fed and starved conditions (figs. S5B, C, and D). Cluster 2 comprises metabolites that increased or decreased during starvation (figs. S5B, C, and D). Cluster 3 comprises metabolites that decreased mainly in starved mice (figs. S5B, C, and D).

Although the directions of change (increase or decrease) were consistent between fed and starved mice for many metabolites (fig. S5D), temporal patterns were distinct between the two conditions (fig. S5B). Consistently, no significant correlation was observed between the time courses of metabolite concentrations in fed and starved mice (fig. S6A). In addition, two-way ANOVA detected significant differences between fed and starved conditions, as well as significant interactions between condition and time in many metabolites (fig. S6B, and C). These data suggest that most of the changes observed in starved mice were starvation-dependent.

Hereafter, we defined this new dataset with time intervals 30 minutes as “fine dataset”, while the previous estimate as “coarse dataset”, and compared their results. We identified 117 commonly measured metabolites between the previous^10^ and current datasets. We defined early metabolites as those whose onset values estimated from the “coarse dataset” were less than 2 hours after starvation (Fig. 2). Among 35 early metabolites that were reproducibly measured in both datasets, 33 were significantly responsive in the “fine dataset” (Fig. 8D), suggesting the validity of the estimation from the “coarse dataset” that these metabolites initiated their responses to starvation within 2 hours.

We then applied the same piecewise linear model to the “fine dataset”. All estimated onset values of these 33 metabolites were within 60 minutes after food deprivation, with a median 21.5 minutes (Fig. 8E, Table S5). These data support the early onset of responses to starvation, a conclusion originally derived from the onset values inferred from the previous dataset.

To examine the early responses of metabolites associated with different metabolic pathways, we inspected their temporal profiles in fed and starved mice (Fig. 8F–L). Hepatic glycogen content decreased during the first 30 minutes in both conditions (Fig. 8F). Among metabolites associated with glycolysis and gluconeogenesis, F1,6P (Fig. 8G), G6P (Fig. 8H), and lactate (Fig. 8I) exhibited decreases by 30 minutes in starved mice. Urea also exhibited an initial decrease in both conditions (Fig. 8J). Although our CE-MS analysis did not directly cover metabolites assigned to the KEGG fatty acid degradation pathway, it included metabolites closely associated with fatty acid metabolism. The concentration of 3-hydroxybutyrate increased by 30 minutes after food deprivation (Fig. 8K), whereas carnitine, which participates in the mitochondrial transport of long-chain fatty acids, decreased during the same interval (Fig. 8L). As shown above, widespread changes in hepatic metabolome were observed early and in parallel among metabolic pathways.

Although some of these metabolites were responsive in both fed and starved conditions, two-way ANOVA detected significant differences between conditions or significant interactions between condition and time in many metabolites (figs. S6B and C, Table 1), indicating that the temporal responses differed between fed and starved mice. Taken together, these data demonstrate that representative metabolites in each metabolic pathway initiate their responses to starvation in parallel, typically within 30 minutes, supporting the parallel onset among metabolic pathways inferred from the “coarse dataset” (Fig. 3).

**Table 1.**
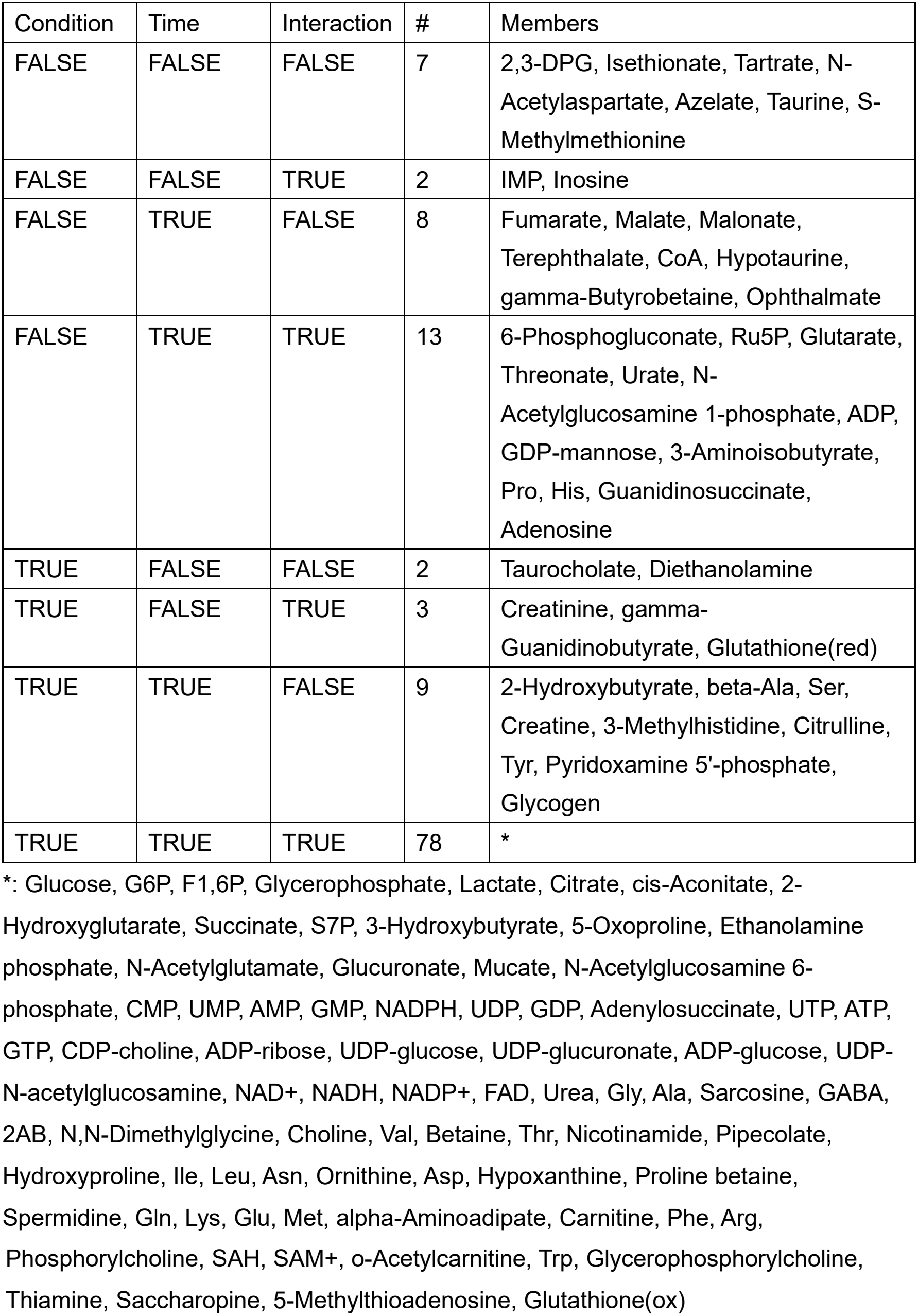
Classification of metabolites based on two-way ANOVA (figs. S6B, C)

| Condition | Time | Interaction | # | Members |
|---|---|---|---|---|
| FALSE | FALSE | FALSE | 7 | 2,3-DPG, Isethionate, Tartrate, N-Acetylaspartate, Azelate, Taurine, S-Methylmethionine |
| FALSE | FALSE | TRUE | 2 | IMP, Inosine |
| FALSE | TRUE | FALSE | 8 | Fumarate, Malate, Malonate, Terephthalate, CoA, Hypotaurine, gamma-Butyrobetaine, Ophthalmate |
| FALSE | TRUE | TRUE | 13 | 6-Phosphogluconate, Ru5P, Glutarate, Threonate, Urate, N-Acetylglucosamine 1-phosphate, ADP, GDP-mannose, 3-Aminoisobutyrate, Pro, His, Guanidinosuccinate, Adenosine |
| TRUE | FALSE | FALSE | 2 | Taurocholate, Diethanolamine |
| TRUE | FALSE | TRUE | 3 | Creatinine, gamma-Guanidinobutyrate, Glutathione(red) |
| TRUE | TRUE | FALSE | 9 | 2-Hydroxybutyrate, beta-Ala, Ser, Creatine, 3-Methylhistidine, Citrulline, Tyr, Pyridoxamine 5'-phosphate, Glycogen |
| TRUE | TRUE | TRUE | 78 | * |

\*: Glucose, G6P, F1,6P, Glycerophosphate, Lactate, Citrate, cis-Aconitate, 2-Hydroxyglutarate, Succinate, S7P, 3-Hydroxybutyrate, 5-Oxoproline, Ethanolamine phosphate, N-Acetylglutamate, Glucuronate, Mucate, N-Acetylglucosamine 6-phosphate, CMP, UMP, AMP, GMP, NADPH, UDP, GDP, Adenylosuccinate, UTP, ATP, GTP, CDP-choline, ADP-ribose, UDP-glucose, UDP-glucuronate, ADP-glucose, UDP-N-acetylglucosamine, NAD+, NADH, NADP+, FAD, Urea, Gly, Ala, Sarcosine, GABA, 2AB, N,N-Dimethylglycine, Choline, Val, Betaine, Thr, Nicotinamide, Pipecolate, Hydroxyproline, Ile, Leu, Asn, Ornithine, Asp, Hypoxanthine, Proline betaine, Spermidine, Gln, Lys, Glu, Met, alpha-Aminoadipate, Carnitine, Phe, Arg, Phosphorylcholine, SAH, SAM+, o-Acetylcarnitine, Trp, Glycerophosphorylcholine, Thiamine, Saccharopine, 5-Methylthioadenosine, Glutathione(ox)

Taken together, these findings reveal widespread early and parallel molecular responses to starvation across multiple omic layers and metabolic pathways.

## Discussion

In this study, we investigated the timing and extent of early molecular responses to starvation in mouse liver. By analyzing time-series multi-omics data, we found that molecular responses with estimated onset times within the first 2 hours of food deprivation were present across all five omic layers (Fig. 2). Although *t*-half values differed significantly among metabolic pathways essential for adaptation to starvation, their estimated onset distributions overlapped extensively (Fig. 3). Within individual metabolic pathways, we observed substantial variation in onset values among molecular species and between regulatory layers (Figs. 4–7). Furthermore, metabolomic measurements at 30-minute intervals revealed widespread early and parallel changes in the hepatic metabolome during the first 2 hours of food deprivation (Fig. 8). Together, these findings demonstrate that the early stages of hepatic metabolic adaptation involve molecular changes across a broad range of metabolic processes in parallel.

Classical studies of starvation have characterized the changing contributions of glycogenolysis, gluconeogenesis, fatty acid oxidation, and ketogenesis to whole-body energy metabolism^1,3,4^. These processes overlap in time, and their relative contributions vary with the duration of starvation. An important distinction is that the time at which a metabolic process becomes a major contributor to fuel supply can differ from the time at which its associated molecules begin to respond. For example, although the contribution of ketone bodies to energy supply increases during prolonged starvation, we observed an early increase in hepatic 3-hydroxybutyrate levels (Figs. 1 and 8). Our findings complement the physiological characterization of starvation by providing information about the timing of molecular changes associated with these metabolic processes.

Early and parallel initiation of the responses to starvation has been suggested by previous studies, albeit with important limitations. Regarding early onset, hormonal^5^ and neuronal^18^ responses are known to occur within the first hours of food deprivation. These observations, however, concern upstream signals or whole-body readouts; whether the downstream metabolic output of the liver is engaged as early, and across multiple omic layers, had not been shown. Regarding parallel onset, transcriptomic studies have reported that metabolic pathways are activated in parallel rather than sequentially^7–9^. This evidence was based on the co-occurrence of changes at time points no earlier than 3 hours after food deprivation, and the onset of each response has not been neither quantified nor compared statistically across pathways yet. In the present study, we defined the onset as a quantity distinct from the *t*-half, estimated it for every responsive molecule across multiple omic layers, compared it statistically across metabolic pathways, and validated the results by an independent experiment at 30-minute resolution. This approach provides quantitative evidence for the early and parallel onset of the responses to starvation.

In our previous study, we identified sequential activations of the metabolic pathways that are essential for adaptation to starvation^10^. However, the timing of molecular responses in that study was characterized using *t*-half values, in which the effects of onset and rate are mixed. Here, by introducing the onset as a distinct metric, we show that this temporal order reflects differences in how early the responses proceed, rather than when they begin: the onsets are parallel across pathways, whereas the *t*-half values are staggered. The two views are therefore complementary rather than contradictory, describing the initiation and the progression of the same responses.

The parallel onset but staggered completion across pathways (Fig. 3) suggests that the timing of initiation and the timing of completion are governed by different factors. The parallel onset indicates that the pathways are engaged by regulatory inputs at the same time, whereas the differences in endpoint and *t*-half likely reflect pathway-specific capacities—such as the size of the available substrate pool and the amount of energy each fuel can provide—rather than differences in the timing of their regulation. Glycogen degradation illustrates this: it begins almost immediately, yet its completion is set by the depletion of the finite glycogen pool (Fig. 4). Because lipid stores are far larger than glycogen stores^20^, fatty acid degradation can sustain its response over a much longer period, consistent with its later completion (Fig. 3).

In glycogen degradation, the decrease of glycogen preceded any change in the abundance of Pygl (responsible for glycogen degradation), which decreased rather than increased, and only after glycogen had been depleted (Fig. 4). Glycogen degradation is therefore initiated without an increase in enzyme abundance, most likely through post-translational or allosteric activation of pre-existing Pygl, whereas the later decrease of Pygl may reflect the loss of its substrate. This dissociation illustrates that the onset of a pathway can be set by the regulation of pre-existing enzymes rather than by changes in their amount.

In gluconeogenesis, the key metabolites, the phosphorylation of Pfkl, and the abundance of the rate-limiting enzyme Pck1 all responded within 2 hours (Fig. 5). Because Pck1 is regulated mainly at the transcriptional level^16^, this indicates that gluconeogenesis is engaged early at every regulatory level, including transcription-dependent changes in enzyme abundance.

In amino acid degradation, the wide variation in onset values and the non-monotonic dynamics of urea likely reflect the divergent behavior of individual amino acids during starvation (Fig. 6). Alanine, a major gluconeogenic substrate, decreased, whereas the branched-chain amino acid valine increased. This divergence is consistent with the known reallocation of amino acids during fasting, in which alanine is consumed for hepatic gluconeogenesis^22–25^ while branched-chain amino acids rise through muscle protein breakdown^26^. Such differential handling of individual amino acids may underlie the complex dynamics of urea, the final product of amino acid degradation.

In fatty acid degradation, the delayed onset of the intermediate steps was confined to the metabolite and enzyme-abundance levels, whereas the phosphorylation of the same intermediate enzymes responded as early as the entry and exit of the pathway (Fig. 7). One interpretation is that the pathway is switched on at both ends and by post-translational modification throughout, so that ketone bodies can be produced early, while the initial flux is buffered by the pre-existing pool of intermediate metabolites. Consistent with this, medium-chain acylcarnitines showed a transient decrease at the beginning of starvation (Fig. 7Q), as expected if the intermediate pool is consumed before its replenishment catches up. The abundances of the intermediate enzymes began to increase only approximately 10 hours after food deprivation, suggesting that phosphorylation mediates the acute response, whereas changes in enzyme abundance sustain the response once starvation is prolonged. Under this view, the full capacity of fatty acid degradation is built up gradually.

The “fine dataset” provided a detailed view of the early hepatic response to starvation. Of the 122 metabolites measured, 96 exhibited significant interactions between feeding condition and time during the first 2 hours (Table 1). These included metabolites associated with carbohydrate metabolism, amino acid metabolism, and ketogenesis. Among the 35 metabolites with estimated onset values of less than 2 hours in the “coarse dataset”, 33 exhibited significant changes from baseline in starved mice during the same interval in the “fine dataset” (Fig. 8D). These findings support the widespread occurrence of early metabolic changes in the liver.

The observed early metabolic changes raises the question of how the liver responds to starvation during its earliest stages. Changes in circulating insulin can occur within 2 hours of food deprivation^5^, and neural responses to food deprivation can occur before the accumulation of a substantial energy deficit^6^. These observations suggest that hormonal and neural signals may contribute to the early coordination of hepatic metabolism. Changes in the supply of nutrients from the gastrointestinal tract and other metabolic organs may also contribute to these responses. The relative contributions of these mechanisms to the early molecular changes observed in the liver remain to be determined.

The responses to starvation began within 30 minutes of food deprivation (Fig. 8). This observation should be interpreted in light of the feeding behavior of mice and the design of our experiment. Ten-week-old male C57BL/6J mice feed approximately every hour during the dark (active) phase and every 3 hours during the light (resting) phase, and their energy intake rises toward the end of the light phase^27^. We removed food at 18:00, 2 hours before the start of the active phase, so that food deprivation coincided with the period in which mice would otherwise begin to feed intensively; the stimulus of starvation was therefore expected to be substantial from the outset. In the “fine dataset”, fed controls that were subjected to the same handling procedures, including cage change, and sampled at the same time points were included alongside the starved mice. The contribution of the time of day and the handling procedure to the observed responses was assessed by comparing fed and starved mice (fig. S6) and is discussed in the limitations below.

One of the limitations of this study is that the onset values were estimated by model fitting rather than measured directly. However, three lines of evidence support the validity of the estimates. First, the goodness of fit and the reproducibility of the estimation were assessed for every molecule, and only molecules passing both criteria were analyzed (fig. S2). Second, an independent Bayesian change-point approach (mcp)^11^, which differs from our method in both formulation and inference, yielded onset values consistent with ours across the omic layers (fig. S3), indicating that the conclusions do not depend on the particular estimation method. The agreement was weaker for FFA and acyl species, likely because of their more complex time courses and the small number of molecules in this layer. The early onset, which was observed in every omic layer, is unaffected by this uncertainty, and the parallel onset including fatty acid degradation was independently confirmed by the validation experiment (Fig. 8). Third, in the “fine dataset”, onset values estimated with the same model were corroborated by the first time points of significant change (figs. S5F and H), and confirmed the early and parallel onset (Fig. 8). The convergence of these independent lines of evidence indicates that our conclusions are robust to the uncertainty inherent in the estimation.

Another limitation is that the “fine dataset” measured only the metabolome. We chose this layer for two reasons. First, metabolites showed the early onset values among the omic layers (fig. S4), making the metabolome one of the most sensitive layers for testing whether the responses begin early and in parallel. Second, a power analysis based on the effect sizes in the previous dataset indicated that the metabolome requires the smallest number of replicates to detect the early changes, whereas the other layers would require substantially more (Table S3). Because representative metabolites of all four metabolic pathways were measured, the parallel onset among pathways was also validated at the metabolite level (Fig. 8).

Further limitation is that the time courses may include changes that are independent of starvation, such as those driven by circadian rhythm or by the handling of mice. Because the 24-hour time course starts and ends at the same time of day, a purely circadian change would return to its baseline at 24 hours, a time course that our three-phase model (Fig. 2) cannot fit; such molecules should therefore have been excluded by the quality check (fig. S2). A circadian component superimposed on a genuine response to starvation, however, cannot be removed in this way and may bias the estimated onset and endpoint values. Our main conclusion—the early and parallel onset—rests on changes within the first 2 hours, a window over which circadian changes are expected to be small, and the validation experiment covered this window with fed controls handled and sampled in parallel. Some metabolites, including glycogen and urea, changed within 30 minutes in both fed and starved mice, and the direction of change was often shared between the two conditions (fig. S5D), indicating that the time of day or the handling procedure contributes to the earliest changes. Nevertheless, the time courses of fed and starved mice were not significantly correlated for any metabolite (fig. S6A), and two-way ANOVA detected a significant effect of condition or a significant condition-by-time interaction for 107 of 122 metabolites (fig. S6B, C and Table 1), indicating that the time courses diverged between the conditions. Thus, although a starvation-independent component is present, the starvation-dependent responses could have been observed. The later features of the responses, such as the endpoint and *t*-half, may be partly influenced by superimposed circadian changes, whereas the early and parallel onset is considered robust to this confounding.

Finally, we characterized when the responses to starvation begin but did not identify what drives their early and parallel onset. Dissecting this mechanism is inherently challenging. The nutritional environment of starvation is not a uniform depletion of nutrients but a structured redistribution, in which individual amino acids rise or fall depending on their metabolic roles, as discussed above (Fig. 6). Such a structured, multidimensional input cannot be reproduced by conventional cell-culture models that remove nutrients uniformly, making the phenomenon difficult to reconstitute in vitro. At the same time, acute, factor-specific perturbation within the first hours of fasting, together with a comprehensive multi-omic readout, remains technically demanding in vivo. Elucidating the driving mechanism will therefore require experimental systems that recapitulate the structured nutritional and hormonal environment of physiological fasting.

---

**figure S1 Temporal information that could not be captured by *t*-half values in lipids, FFA and acyl-species, proteins, and phosphorylation events.**

Heatmaps of the time courses of decreased (**A**) or increased (**B**) lipids, decreased (**C**) or increased (**D**) FFA and acyl-species, decreased (**E**) or increased (**F**) proteins, and decreased (**G**) or increased (**H**) phosphorylation events during starvation in WT mice. The x-axis represents time, and the y-axis represents molecules sorted by their *t*-half values. Colors indicate the log2 fold change relative to 0 hours (purple, decrease; orange, increase). The *t* -half value of each metabolite is shown as a color gradient from pink (small) to cyan (large). The significance of the change between 0 and 2 hours is shown as a binary heatmap (white, significant; black, not significant).

**figure S2 Quality assessment of the estimated onset values**

Distributions of R-squared values between measured and simulated time-courses using the estimated parameters (Rsq; **A**, **D**, **G**, **J**, and **M**), standard deviations (SD; **B**, **E**, **H**, **K**, and **N**) of the estimated onset values, and scatter plots for Rsq versus SD (**C**, **F**, **I**, **L**, and **O**) for responsive metabolites (**A**-**C**), lipids (**D**-**F**), FFA and acyl species (**G**-**I**), proteins (**J**-**L**), and phosphorylation events (**M**-**N**). Responsive molecules were defined in the previous study^10^. The x-axis represents Rsq (**A**, **C**, **D**, **F**, **G**, **I**, **J**, **L**, **M**, and **O**) or SD (**B**, **E**, **H**, **K**, and **N**), and the y-axis represents the number of molecules (**A**, **B**, **D**, **E**, **G**, **H**, **J**, **K**, **M**, and **N**) or SD (**C**, **F**, **I**, **L**, and **O**). Dotted lines indicate the threshold for quality assessment of the estimation (Rsq greater than 0.6 and SD less than 2). In the scatter plots, black dots denote molecules that met the criteria, and gray dots indicate those that did not.

**figure S3 Convergence of the mcp inference and its agreement with our onset estimates.**

(**A–E**) Scatter plots of the maximum Gelman–Rubin statistic (R̂, horizontal axis) of all 5 parameters versus the standard deviation (SD, vertical axis) of the posterior distribution of cp_1 (the onset value) for FFA and acyl species (**A**), lipids (**B**), metabolites (**C**), proteins (**D**), and phosphorylation events(**E**). The marginal distributions of R̂ and SD are shown as histograms on the bottom and at the left of each scatter plot, respectively. Red lines indicate the thresholds used in our quality check (R̂ = 1.1 and SD = 2 hr); molecules falling in the lower left region of each panel (R̂ < 1.1 and SD < 2 hr) were regarded as accurately inferred. All circles denote significantly changed molecules. Red-outlined circles indicate molecules whose onset values estimated by our method and passed our quality check and were therefore analyzed in this study, whereas gray-outlined circles indicate those that did not. Filled circles indicate molecules that passed the quality check of MCP, and open circles indicate those that did not. Note that the axis ranges differ among panels. (**F–J**) Onset values estimated by our method (vertical axis) plotted against those estimated by MCP (horizontal axis) for metabolites (**F**), lipids (**G**), FFA and acyl species (**H**), proteins (**I**), and phosphorylation events (**J**). Correlation coefficient (Rho) and *Q*-values for significantly changed molecules that meet the criteria of our QC in both methods are shown above the plot. Units are hours. Symbols are as in (**A–E**).

**figure S4 Distributions of estimated onset times across omic layers.**

Onset values of the molecules in each omic layer are visualized. The omic layers are ordered along the x-axis by their median onset values (center lines of the box plots), and each molecule is represented by a dot. The y-axis represents the onset values. Boxplots show the median (center line), the 25th and 75th percentiles (box), and the whiskers extend to the most extreme data points within 1.5× the interquartile range. The *P* value from the Kruskal-Wallis test is shown above the panel, and those from Dunn–Šidák post-hoc tests are shown above the lines indicating pairs of omic layers with significant differences (*P* < 0.05).

**figure S5 Overview of metabolome data with a fine temporal resolution**

(**A**) Silhouette coefficients for 2 to 20 clusters. Red indicates the maximum silhouette coefficient. Hierarchical clustering was performed using Euclidean distance and Ward’s method. (**B**) Normalized time courses shown as log2 fold change (FC) relative to the geometric means of fed and starved mice at 0 minutes in each cluster. The x-axis represents time, and the y-axis represents log2 FC relative to the geometric mean of fed and starved mice at 0 minutes. (**C**) Heatmap of the time courses of significantly responsive metabolites within 120 minutes in fed or starved mice. Colors indicate the log2 FC relative to the geometric mean of fed and starved mice at 0 minutes. (**D**) Color bars indicating the increase (orange), decrease (purple), or no change (white) within 120 minutes. (**E**) *T*-half, (**F**) onset, and (**G**) endpoint values of each metabolite, colored by a gradient from pink (early, 0 minutes) to cyan (late, 120 minutes). (**H**) Initial significant timepoints, represented by pink (30 minutes), light pink (60 minutes), light blue (90 minutes), and cyan (120 minutes).

**figure S6 Comparison of temporal profiles between fed and fasted mice.** (**A**)

Distribution of correlation coefficients between fed and starved mice. Gray bars indicate all correlation coefficients, and black bars indicate significant correlation coefficients. No significant correlations were observed. (**B**) Schematic illustration of two-way ANOVA comparing fed versus starved conditions, time-dependent changes, and their interactions. (**C**) UpSet plot showing the number of metabolites with significant differences between fed and starved conditions, significant time-dependent changes, or significant interaction effects.

## Supplementary table titles and legends

**Table S1: Results of estimate of onset values**

This file includes all the estimated onset, rate, and intercept, and calculated *t*-half and endpoint values. Also, results of our quality check including *R*^2^ between the reconstructed time-course using the representative estimates and the original full-data time-point means (Rsq_with_data), standard deviation of the onset estimates across five iterations (std), and the final decisions (QCresult) were included. KEGGpathway column includes ID of glycolysis/gluconeogenesis (mmu00010), arginine biosynthesis (mmu00220), Starch and sucrose metabolism (mmu00500), and fatty acid degradation (mmu00071).

**Table S2: Results of Bayesian change-point analysis (mcp)**

This file includes results of Bayesian change-point analysis (mcp). The five parameters of the mcp model are defined as follows: cp_1, first change point (onset); cp_2, second change point (endpoint); int_1, initial level; time_2, rate; and sigma_1, residual standard deviation, assumed to be constant across time points within each fitted time course. For each model parameter, mean denotes the posterior mean; lower and upper denote the lower and upper bounds of the 95% highest-density credible interval, respectively; Rhat denotes the Gelman–Rubin convergence diagnostic; and n_eff denotes the effective sample size of the MCMC draws, accounting for autocorrelation.

**Table S3: Estimated replicate numbers**

This file includes the estimated replicate numbers for each molecule at each time point.

**Table S4: All the measured metabolome**

This file includes all data of metabolome in this study (the “fine dataset”). The columns represent biological samples (SO_001-SO_100), whose biological conditions are summarized in ’Sample_information’ tab. The rows represent molecules. The units were nmol/mg-protein. Most metabolites were measured by CE-TOFMS, while glucose was measured by CE-QqQMS and glycogen was measured by glycogen assay kit.

**Table S5: Results of estimate of onset values for the “fine dataset”**

This file includes all the estimated onset, rate, and intercept, and calculated *t*-half and endpoint values from the “fine dataset”. Also, results of our quality check including *R*^2^ between the reconstructed time-course using the representative estimates and the original full-data time-point means (Rsq_with_data), standard deviation of the onset estimates across five iterations (std), and the final decisions (QCresult) were included.

## Materials and methods

### Previously published multi-omics dataset

We reanalyzed previously published time-series multi-omics data from the livers of wild-type mice subjected to food deprivation for 0, 2, 4, 6, 8, 12, 16, or 24 hours^10^. The dataset included metabolites, lipids, free fatty acids and acyl species, proteins, and phosphorylation events. Molecular features classified as responsive to starvation in the previous study (one-way ANOVA, *P* < 0.025) were included in the present analysis.

### Mouse experiments

All the mouse experiments were conducted under the approval by the animal ethics committee of the University of Tokyo. Ten-week-old C57BL/6J mice were purchased from Japan SLC Inc. Mice were fed or starved for 0, 30, 60, 90, and 120 minutes from approximately 18:00, euthanized by cervical dislocation, and livers were dissected followed by immediate frozen in liquid nitrogen. Frozen livers were crushed with ShakeMaster NEO (BMS).

### Metabolomic analysis

Metabolomic analysis was conducted as previously described^20^. Total metabolites and proteins were extracted with methanol:chroloform:water (2.5:2.5:1). Precisely, approximately 40 mg of liver tissue was homogenized in 500 µl of ice-cold methanol, followed by addition of chloroform (500 µl) and water (200 µl). Internal standards [20 μM l-methionine sulfone (Wako), 2-morpholinoethanesulfonic acid, monohydrate (Dojindo), and d-camphor-10-sulfonic acid (Wako)] for normalization of peak intensities of mass spectrometry (MS) among runs were contained in methanol. After centrifugation (4,600g, 15 min, 4°C), the aqueous layer was filtered by a 5-kDa cutoff filter (UFC3LCCNB-HMT, Human Metabolome Technologies) to remove protein contamination. Also, proteins were precipitated from the interphase layers by addition of methanol (800 µl), followed by centrifugation (12,000g, 15 min, 4°C). Followed by wash by 1 ml of ice-cold 80% methanol, pellets were resuspended in 500 µl of water, sonicated with a Bioruptor (UCW-310, COSMO BIO), and added 500 µl of 2% SDS and 100 mM Tris-HCl, pH 8.8. The pellets were lysed for 1 hour at 4°C in 1 ml of 1% SDS and 50 mM Tris-HCl, pH 8.8. Total protein concentration was measured by bicinchoninic acid (BCA) assay (23227, Thermo Fisher Scientific) to normalized concentrations among samples.

Filtered aqueous layer (150 µl) was centrifuged for 1.5 hour with Labconco Refrigerated CentriVap Vacuum Concentrator (LABCONCO) and resuspended in 50 µl of water containing the reference compounds [200 μM each of trimesate (206-03641, Wako) and 3-aminopyrrolidine (404624, Sigma-Aldrich)]. Resuspension was diluted 50-fold with water for glucose measurement and 10-fold for the measurement of anionic and cationic metabolites. Diluted samples were subjected to metabolomic analysis with an Agilent 7100 capillary electrophoresis system (Agilent Technologies) and Agilent 6230 time-of-flight mass spectrometer (TOFMS) system for anionic and cationic compound or Agilent 6410 triple quadrupole tandem mass spectrometer (QqQMS) for glucose.

Cationic compounds were identified and quantified following the procedures described previously^21–23^. CE was performed under the following conditions: capillary, fused silica (50 µm i.d. × 100 cm); buffer, 1 M formic acid; voltage, +30 kV; temperature, 20 °C; pressure injection, 50 mbar for 5 sec (approximately 5 nL); preconditioning, 4 min at run buffer. TOFMS was performed under the following conditions: ion source, ESI; polarity, positive; capillary voltage, 4,000 V; fragmentor, 75 V; skimmer, 50 V; OCT RFV, 500 V; drying gas, nitrogen (10 L/min); drying gas temperature, 300°C; nebulizer gas pressure, 7 psig; sheath liquid, 50% (v/v) methanol-water containing 0.01 μM hexakis(2,2-difluoroethoxy)phosphazene; flow rate, 10 μL/min; lock mass, ^13^C isotopic ion of protonated methanol dimer *m*/*z* 66.063061, protonated ion of hexakis(2,2-difluoroethoxy)phosphazene *m*/*z* 622.028963.

Anionic compounds were identified and quantified following the procedures described previously^22–25^. CE was performed under the following conditions: capillary, COSMO (+) (50 µm i.d. × 105 cm); buffer, 50 mM ammonium acetate (pH 8.5); voltage, -30 kV; temperature, 20°C; pressure injection, 50 mbar, 30 sec (approximately 30 nL); preconditioning, 2 min at 50 mM ammonium acetate (pH 3.4) and 5 min at run buffer. TOFMS was performed under the following conditions: ion source, ESI; polarity, negative; capillary voltage, 3,500 V; fragmentor, 100 V; skimmer, 50 V; OCT RFV, 500 V; drying gas, nitrogen (10 L/min); drying gas temperature, 300°C; nebulizer gas pressure, 7 psig; sheath liquid, 5 mM ammonium acetate in 50% (v/v) methanol-water containing 0.01 μM hexakis(2,2-difluoroethoxy)phosphazene; flow rate, 10 μL/min; lock mass, ^13^C isotopic ion of deprotonated acetic acid dimer *m*/*z* 120.038339, hexakis(2,2-difluoroethoxy)phosphazene + deprotonated acetic acid *m*/*z* 680.035541; ESI needle, platinum.

Glucose was measured by Agilent CE-QqQMS system^26^. CE was conducted under the following conditions: capillary, fused silica (50 µm i.d. × 100 cm); buffer, 300 mM diethylamine in water; voltage, +20 kV; temperature, 20°C; pressure injection, 50 mbar, 9 sec (approximately 9 nL); preconditioning, 5 min at run buffer. QqQMS was conducted under the conditions: ion source, ESI; mode, MRM (negative); capillary voltage, 3,500 V; drying gas, nitrogen (10 L/min); drying gas temperature, 300°C; nebulizer gas pressure, 10 psig; sheath liquid, 50% (v/v) methanol-water containing 0.2% (v/v) diethylamine; flow rate 10 μL/min.

Metabolite standards (20 or 50 μM for anionic metabolites, 20 μM for cationic metabolites, and 100 μM for glucose) were analyzed before the samples in each analytical mode. CSA was used as the internal standard for anionic metabolites and glucose, and methionine sulfone for cationic metabolites. Internal standard concentrations were 200 μM in the standards and 20 μM in the methanol–tissue suspensions. Metabolite concentrations in the suspensions were calculated from metabolite/internal standard peak area ratios relative to the corresponding standards, accounting for the difference in internal standard concentrations. Metabolite amounts were calculated using a suspension volume of 0.5 mL and normalized to total protein content (nmol/mg protein). Data analysis was conducted using Master Hands software (ver. 2.20.1.2).

Glycogen content was determined using Glycogen assay kit (700480, Cayman) following to the manufacture’s protocol.

### Clustering analysis

Time courses for the concentration of each metabolite in fed and starved conditions were divided by the geometric mean of concentrations at 0 min and then log2-transformed. Two time courses of fed and starved conditions were combined for each metabolite, and hierarchical clustering was conducted using Euclidean distance and Ward’s method. Metabolites with at least one significantly changed time point comparing 0 minutes in either condition were included in clustering analysis. The number of clusters was determined by Silhouette coefficient.

### Calculation of *t*-half values

*T*-half value was defined as the time when the responses first reached the half of the maximum absolute values of the changes from the initial concentration. Intervals between measured timepoints were linearly interpolated.

### Inference of onset values

Onset value of each molecule was inferred by fitting a continuous piecewise linear model to the measured time-series data. Under the assumption that each response consists of three phases: an initial plateau, a linear transition, and a final plateau, we inferred the onset (*t_onset_*), the rate constant (*m*), and the initial concentration (*y*_0_). The model was formulated as follows:

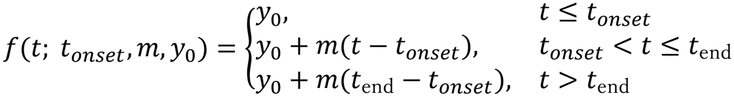

Here, *f*(*t*; *t_onset_*, *m*, *y*_0_), *t*, *t*_1/2_, and *t*_end_ denotes the concentration of a molecule at time *t*, time after starvation, *t*-half, and endpoint values. Placing the *t*_1/2_ midway between the onset and endpoint, endpoint was constrained by *t*_end_ = *t_onset_* + 2 × (*t*_1/2_ − *t_onset_*). The rate constant could be positive or negative, and the endpoint was not restricted to the observation period.

Onset was bounded between 0 hour and *t*-half. The initial concentration of a molecule was bounded within one SD from the mean of measured initial concentration. The absolute slope was limited to the range of individual measurements across all sampling times for each molecular profile and condition, divided by 0.1 h for the previously published dataset or 0.1 min for the finer time-course dataset.

To assess the robustness of onset estimates to the omission of individual observations, reduced datasets were generated by omitting one observation at each sampling time. Each reduced dataset was constructed afresh from the original measurement. Within each sampling time, the observations to be omitted were selected randomly without replacement across iterations. The number of iterations equaled the minimum sample count across sampling times (five for the previously published dataset and ten for the finer time-course dataset). Means were recalculated from the remaining observations, omitting missing measurements.

For each reduced dataset, parameters (*t_onset_*, *m*, and *y*_0_) were estimated by minimizing the sum of squared relative residuals to measured data.

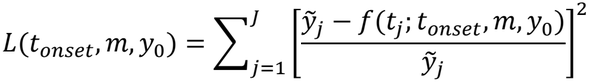

where *J* is the number of sampling times and *ỹ_j_* denotes the mean of the remaining observations at time *t_j_*. Optimization was conducted by genetic algorithm of MATLAB (ga; population size, 50), followed by nonlinear least squares optimization with lsqnonlin. Initial values of genetic algorithm were zero for onset and rate, and the full-data baseline mean for initial concentrations. The random-number generator was initialized with seed 0 using the Mersenne Twister algorithm.

The componentwise medians of the fitted parameter values across deletion iterations were used as the representative estimates, without a further fit to the full dataset. The sample standard deviation of the onset estimates across these iterations was used as a measure of robustness to observation deletion. Goodness of fit was evaluated using the reconstructed time-course using the representative estimates and the original full-data time-point means:

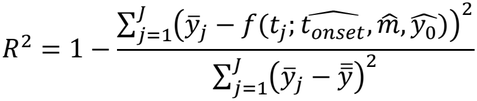

where *ȳ_j_* is the original mean at time *t_j_* and *ȳ̄* is the mean of those time-point means. Estimates passed quality control when *R*^2^>0.6 and the onset standard deviation was below 2 h for the previously published dataset or below 20 min for the finer time-course dataset.

### Bayesian change-point analysis (mcp)

Bayesian change-point analysis was conducted using the R package mcp^11^. Individual replicate measurements were analyzed after excluding nonfinite responses. For each molecular time course, we used a Gaussian observation model with a residual standard deviation shared across time points. The mean response comprised an initial plateau, a linear segment, and a final plateau connected continuously by two change points. The model had five parameters: the two change points (onset and endpoint), the initial concentration, the rate, and the residual standard deviation.

The prior for the first change point was uniform between zero and the *t*-half value. The initial concentration had a normal prior with the mean and standard deviation of the measured data. The slope prior was uniform within the range of replicate-level values divided by the minimum sampling interval (2 hours). Note that the second change point was estimated as an additional free parameter.

Sampling used three chains with the mcp argument iter set to 10,000. Other sampler settings and priors for the second change point and residual scale followed the defaults of the package. Onset was summarized by the posterior mean of the first change point, and its posterior standard deviation was calculated from draws pooled across chains. Estimates passed quality control when the maximum reported *R̂* across the two change points, initial concentration, rate, and residual standard deviation was below 1.1 and the onset posterior standard deviation was below 2 h. Agreement with the MATLAB estimates was assessed by Pearson correlation followed by FDR (Benjamini-Hochberg procedure^27^) among significantly changing features passing MATLAB quality control, MCP quality control, or both.

### Estimation of replicate numbers

The number of replicates required to detect changes within 2 hours after starvation was estimated using the “coarse dataset”. The estimation was conducted for the molecules with an estimated onset values less than 30 minutes that passed our quality check described above.

For each molecule, means and variances at 0 and 2 hours were calculated except for missing values. The mean differences at 30, 60, and 90 minutes from 0 hour were expected to be 25%, 50%, 75%, and 100% of the observed mean difference between 0 and 120 min, respectively, assuming a linear change from 0 to 2 hours. The variance was assumed to be equal during at all time points within 2 hours.

The required number of replicates at each time point was estimated using a normal approximation for the comparison of two independent means, equal sample sizes and potentially unequal variances. Threshold of *P* value was set at 0.05, with target powers of 80%, without adjustment for multiple comparisons.

### Construction of each metabolic pathway

Each metabolic pathway was constructed using KEGG^12–14^ database. Major metabolic reactions, substrates, and products were extracted from the map of glycolysis/gluconeogenesis (mmu00010), arginine biosynthesis (mmu00220), Starch and sucrose metabolism (mmu00500), and fatty acid degradation (mmu00071). Also, metabolic enzymes responsible for the extracted metabolic reactions were identified from KEGG database. For fatty acid degradation, fatty acids, acyl-carnitines, and acyl-CoAs that are not included in the original KEGG map were manually annotated. Molecular features were assigned to multiple pathway groups when they were associated with more than one of the selected metabolic pathways.

### Implementation and statistical analysis

Inference of onset values and statistical tests were conducted using MATLAB 2025a (The MathWorks Inc.). For mcp, R language (version 4.5.1) was used. For preparation of KEGG map, MATLAB, Cygwin, and VANTED^28^ software were used.

For comparison of *t*-half, onset, and endpoint values among metabolic pathways and onset values among omic layes, Kruskal-Wallis test followed by Dunn-Šidák test was conducted. For investigation of distinct temporal responses between fed and starved mice in the fine dataset, calculation of Pearson’s correlations for concentration of each molecule of fed vs starved condition followed by FDR (Benjamini-Hochberg procedure^27^) and two-way ANOVA test comparing fed and starved conditions, time-dependent changes and their interactions was conducted.

To identify significantly responsive metabolites in the fine data set, Welch’s *t*-test comparing 0 min and each timepoint followed by FDR (Storey’s procedure) was conducted. Metabolites with *Q*-values less than 0.05 were defined as significantly changed metabolites. Increased or decreased metabolites were defined by the maximal changes comparing the initial concentration whether positive or negative, respectively.

## Acknowledgments

We thank Kaori Saito and Keiko Kato (Keio University) for their expertise and assistance with metabolome analysis using CE-MS and CE-QqQMS. We thank our laboratory members for critically reading this manuscript and technical assistance with the experiments. We used ChatGPT (OpenAI) and Claude (Anthropic) to assist in manuscript editing and coding.

## Conflict of Interest

The authors declare no competing interests.

## Funding

This work was supported by Japan Society for the Promotion of Science KAKENHI grants JP17H06299 (S.K.), JP17H06300 (S.K.), JP18H03979 (S.K.), JP21H04759 (S.K.), JP23H04946 (S.K.), JP23H04939 (S.K.), JP21K15342 (K.M.), and JP26K01992 (K.M.); Japan Science and Technology Agency (JST) as part of Adopting Sustainable Partnerships for Innovative Research Ecosystem (ASPIRE), grant number JPMJAP24B1 (S.K.); CREST, the Japan Science and Technology Agency grant JPMJCR2123 (S.K., and T.S.); the Uehara Memorial Foundation (S.K.); AMED grant JP21zf0127001 (T.S.); JST, MEXT KAKENHI grant JP23H04946 (T.S.); World Premier International Research Center Initiative (WPI), Human Biology-Microbiome-Quantum Research Center (Bio2Q) (T.S.); and JST FOREST Program grant JPMJFR2052 (A.H.) and JPMJFR261U (H.S.).

## Author contribution

K.M. and S.K. designed the project. K.M. conducted experiments and analysis with the help by H.S. A.H. and T.S. performed metabolomic analysis using CE-MS and CE-QqQMS. The writing group consisted of K.M. and S.K. The study was conceived and supervised by K.M. and S.K.

## Data and code availability

All data are present in the paper or the Supplementary Materials. The code used for the analysis in this paper is available upon request.

## Prior Presentation

A non–peer-reviewed version of this article was submitted to the bioRxiv preprint server ().

## Notes

### Competing Interest Statement

The authors have declared no competing interest.

