## Supplemental figures for "Early and parallel onset of metabolic pathways underlies the apparently slow and sequential fuel shift during starvation"

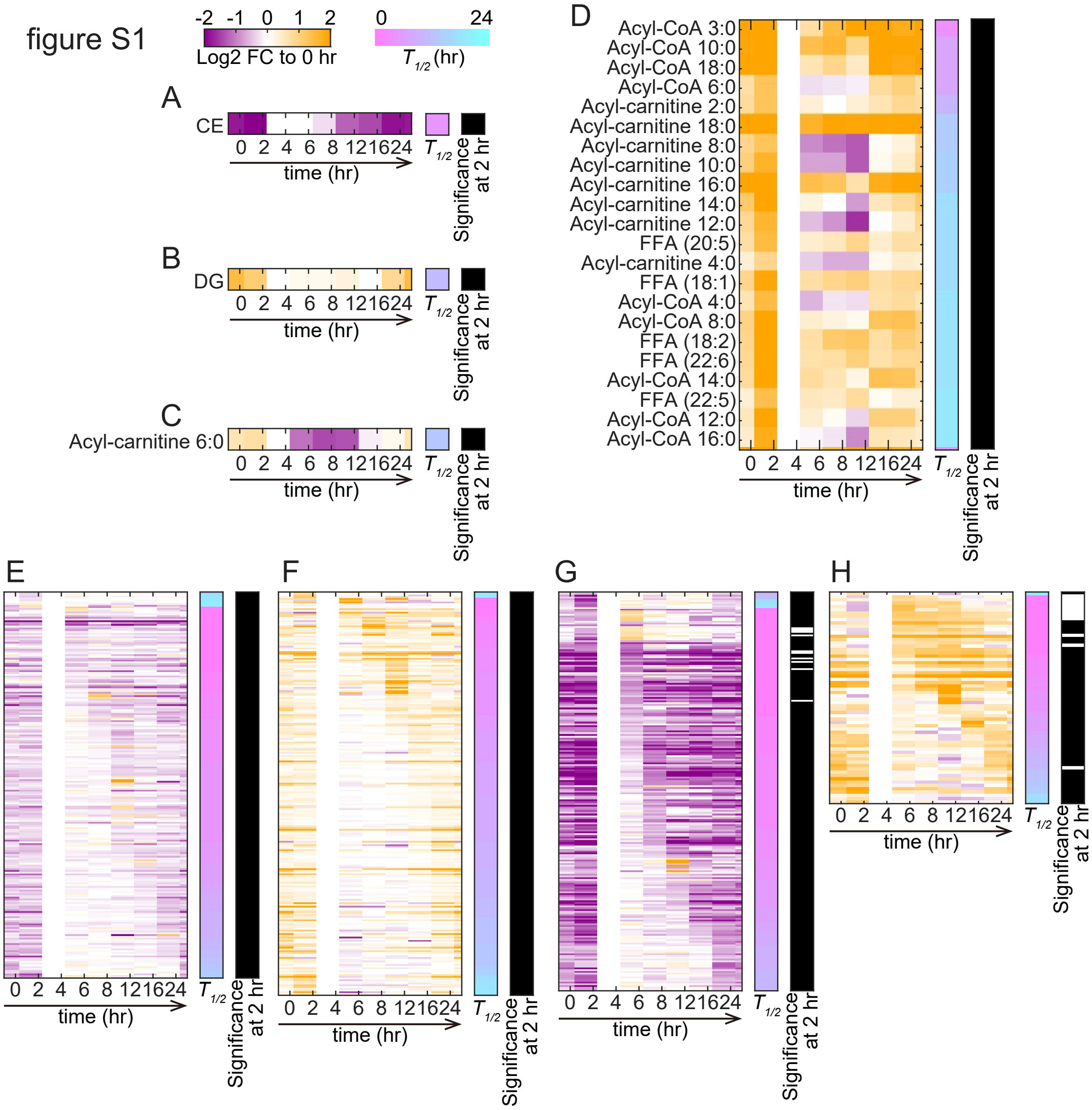


**fig. S1 Temporal information that could not be captured by *t*-half values in lipids, FFA and acyl-species, proteins, and phosphorylation events.**
Heatmaps of the time courses of decreased (**A**) or increased (**B**) lipids, decreased (**C**) or increased (**D**) FFA and acyl-species, decreased (**E**) or increased (**F**) proteins, and decreased (**G**) or increased (**H**) phosphorylation events during starvation in WT mice. The x-axis represents time, and the y-axis represents molecules sorted by their *t*-half values. Colors indicate the log2 fold change relative to 0 hours (purple, decrease; orange, increase). The *t*-half value of each metabolite is shown as a color gradient from pink (small) to cyan (large). The significance of the change between 0 and 2 hours is shown as a binary heatmap (white, significant; black, not significant).

figure S2

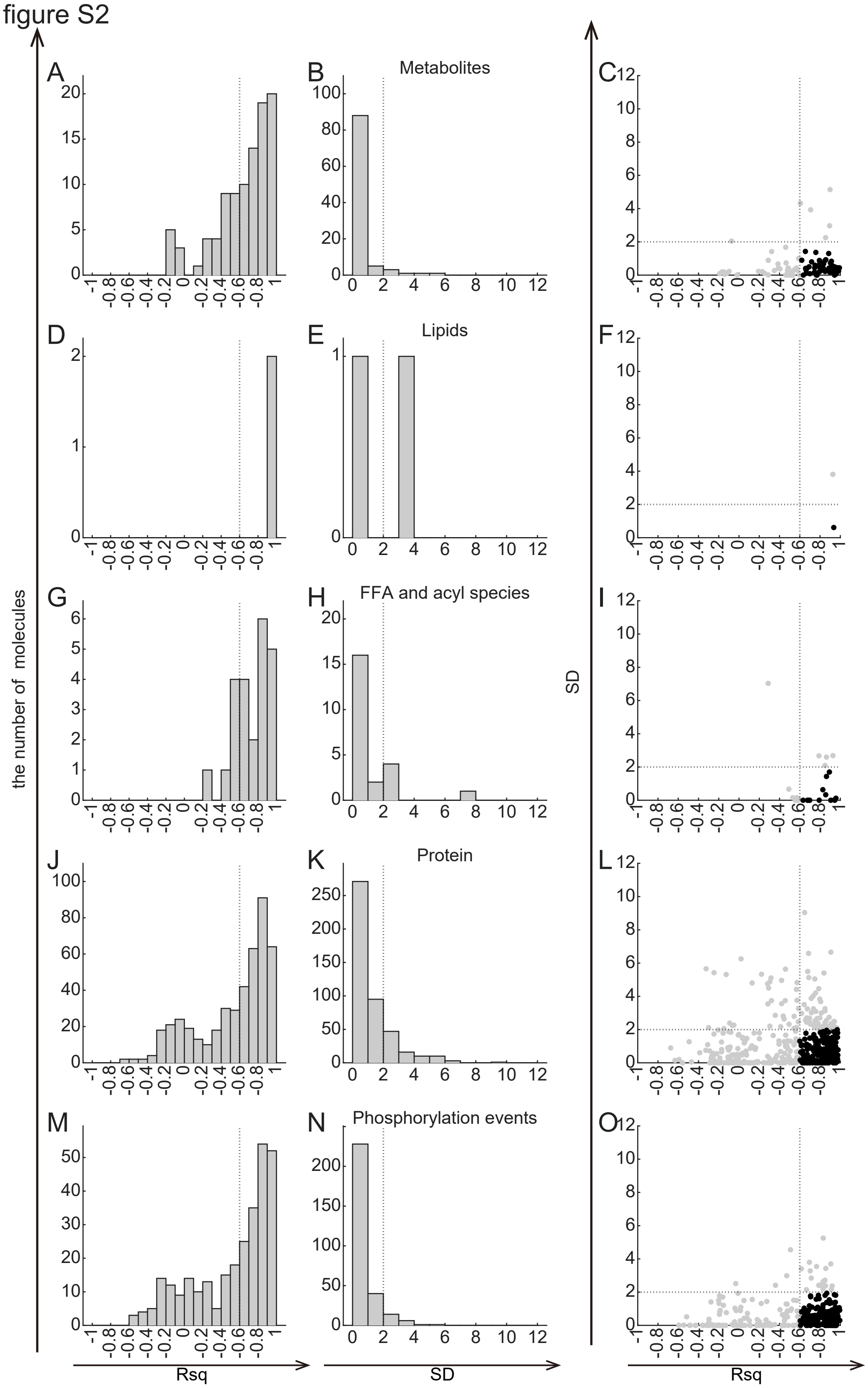


**fig. S2 Quality assessment of the estimated onset values**

Distributions of R-squared values between measured and simulated time-courses using the estimated parameters (Rsq; **A**, **D**, **G**, **J**, and **M**), standard deviations (SD; **B**, **E**, **H**, **K**, and **N**) of the estimated onset values, and scatter plots for Rsq versus SD (**C**, **F**, **I**, **L**, and **O**) for responsive metabolites (**A**-**C**), lipids (**D**-**F**), FFA and acyl species (**G**-**I**), proteins (**J**-**L**), and phosphorylation events (**M**-**N**). Responsive molecules were defined in the previous study[1]. The x-axis represents Rsq (**A**, **C**, **D**, **F**, **G**, **I**, **J**, **L**, **M**, and **O**) or SD (**B**, **E**, **H**, **K**, and **N**), and the y-axis represents the number of molecules (**A**, **B**, **D**, **E**, **G**, **H**, **J**, **K**, **M**, and **N**) or SD (**C**, **F**, **I**, **L**, and **O**). Dotted lines indicate the threshold for quality assessment of the estimation (Rsq greater than 0.6 and SD less than 2). In the scatter plots, black dots denote molecules that met the criteria, and gray dots indicate those that did not.

figure. S3

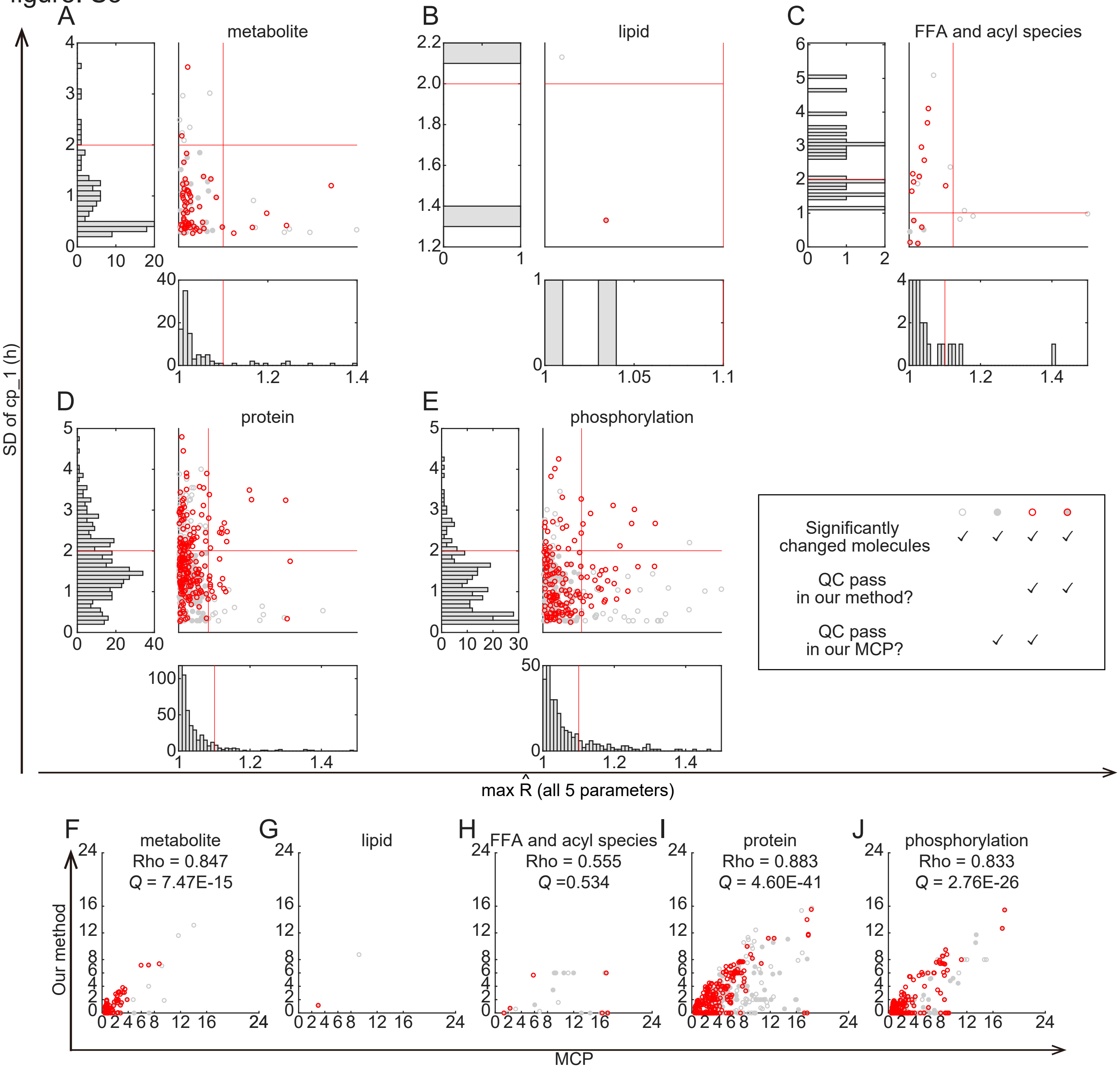



**fig. S3 Convergence of the mcp inference and its agreement with our onset estimates.**
(**A–E**) Scatter plots of the maximum Gelman–Rubin statistic ($\hat{R}$, horizontal axis) of all 5 parameters versus the standard deviation (SD, vertical axis) of the posterior distribution of cp_1 (the onset value) for FFA and acyl species (**A**), lipids (**B**), metabolites (**C**), proteins (**D**), and phosphorylation events (**E**). The marginal distributions of $\hat{R}$ and SD are shown as histograms on the bottom and at the left of each scatter plot, respectively. Red lines indicate the thresholds used in our quality check ($\hat{R} = 1.1$ and SD = 2 hr); molecules falling in the lower left region of each panel ($\hat{R} < 1.1$ and SD < 2 hr) were regarded as accurately inferred. All circles denote significantly changed molecules. Red-outlined circles indicate molecules whose onset values estimated by our method and passed our quality check and were therefore analyzed in this study, whereas gray-outlined circles indicate those that did not. Filled circles indicate molecules that passed the quality check of MCP, and open circles indicate those that did not. Note that the axis ranges differ among panels. (**F–J**) Onset values estimated by our method (vertical axis) plotted against those estimated by MCP (horizontal axis) for metabolites (**F**), lipids (**G**), FFA and acyl species (**H**), proteins (**I**), and phosphorylation events (**J**). Correlation coefficient (Rho) and *Q*-values for significantly changed molecules that meet the criteria of our QC in both methods are shown above the plot. Units are hours. Symbols are as in (**A–E**).

figure S4

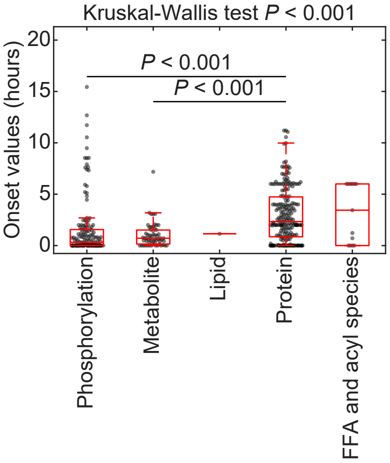


**fig. S4 Distributions of estimated onset times across omic layers.**
Onset values of the molecules in each omic layer are visualized. The omic layers are ordered along the x-axis by their median onset values (center lines of the box plots), and each molecule is represented by a dot. The y-axis represents the onset values. Boxplots show the median (center line), the 25th and 75th percentiles (box), and the whiskers extend to the most extreme data points within 1.5× the interquartile range. The $P$ value from the Kruskal-Wallis test is shown above the panel, and those from Dunn–Šidák post-hoc tests are shown above the lines indicating pairs of omic layers with significant differences ($P < 0.05$).

figure S5

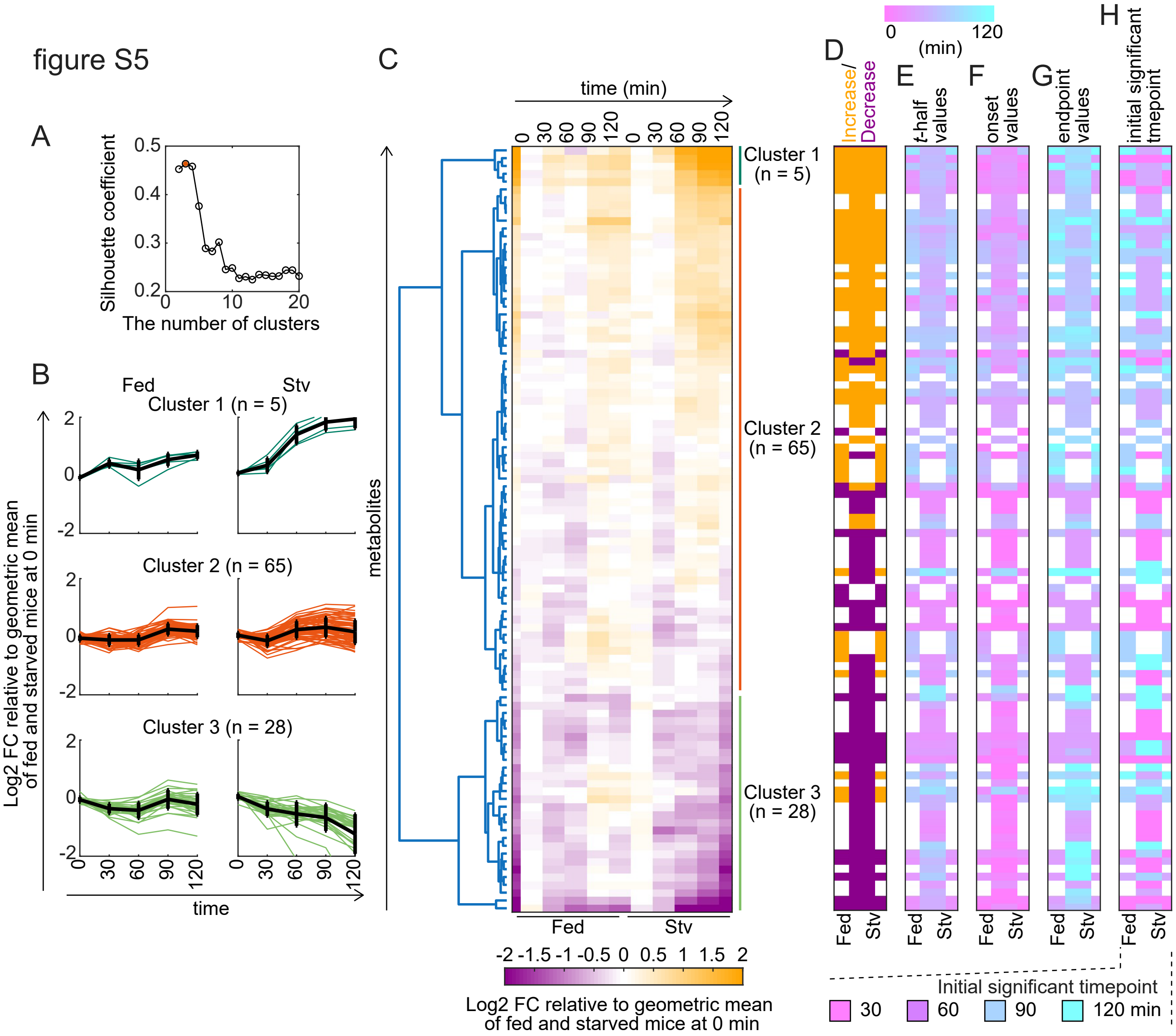


**fig. S5 Overview of metabolome data with a fine temporal resolution.**

(**A**) Silhouette coefficients for 2 to 20 clusters. Red indicates the maximum silhouette coefficient. Hierarchical clustering was performed using Euclidean distance and Ward’s method. (**B**) Normalized time courses shown as log2 fold change (FC) relative to the geometric means of fed and starved mice at 0 minutes in each cluster. The x-axis represents time, and the y-axis represents log2 FC relative to the geometric mean of fed and starved mice at 0 minutes. (**C**) Heatmap of the time courses of significantly responsive metabolites within 120 minutes in fed or starved mice. Colors indicate the log2 FC relative to the geometric mean of fed and starved mice at 0 minutes. (**D**) Color bars indicating the increase (orange), decrease (purple), or no change (white) within 120 minutes. (**E**) *T*-half, (**F**) onset, and (**G**) endpoint values of each metabolite, colored by a gradient from pink (early, 0 minutes) to cyan (late, 120 minutes). (**H**) Initial significant timepoints, represented by pink (30 minutes), light pink (60 minutes), light blue (90 minutes), and cyan (120 minutes).

### figure S6

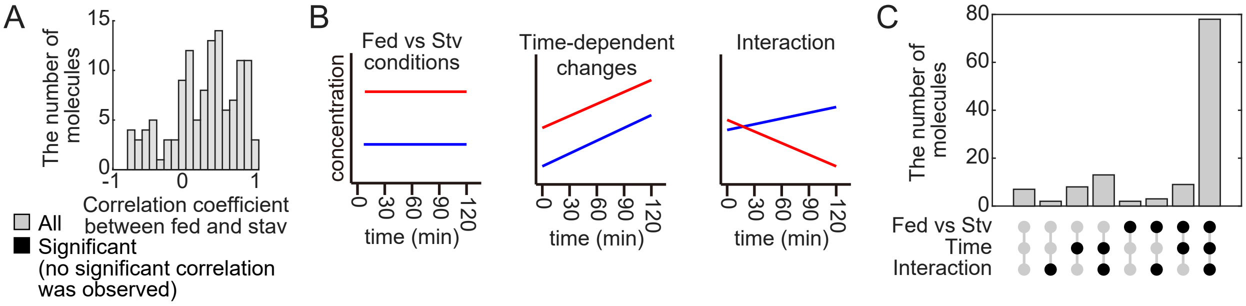



**fig. S6 Comparison of temporal profiles between fed and fasted mice.**
(**A**) Distribution of correlation coefficients between fed and starved mice. Gray bars indicate all correlation coefficients, and black bars indicate significant correlation coefficients. No significant correlations were observed. (**B**) Schematic illustration of two-way ANOVA comparing fed versus starved conditions, time-dependent changes, and their interactions. (**C**) UpSet plot showing the number of metabolites with significant differences between fed and starved conditions, significant time-dependent changes, or significant interaction effects.
